# Entorhinal mutant tau expression disrupts synaptic connectivity and plasticity-dependent hippocampal spatial coding

**DOI:** 10.64898/2026.12.18.775364

**Authors:** Tiffany A. Wong, Emily W. Nickerson, Lionel A. Welz, Danielle Everett, Justice M. Pomeroy-Tuck, Rick Maser, Erik B. Bloss, Christine Grienberger

## Abstract

Synaptic input from layer III of the medial entorhinal cortex (MECIII) shapes CA1 place codes by driving behavioral timescale synaptic plasticity (BTSP), and this circuit is among the earliest and most severely affected by tau pathology in Alzheimer’s disease (AD). Transgenic models expressing mutant tau show hippocampal synapse loss and impaired spatial cognition, but they lack genetically matched controls and cannot isolate cell-type-specific circuit mechanisms. Here, we used Cre-dependent viral strategies to express humanized wild-type tau (hTau^WT^) or P301L mutant tau (hTau^P301L^) exclusively in mouse MECIII neurons. Relative to hTau^WT^, subcellular proteomics showed that hTau^P301L^ preferentially interacted with axonal actin-binding proteins and modulators of actin network dynamics. Although the MECIII axonal innervation of CA1 appeared unchanged, postsynaptic CA1 pyramidal cells lost spine synapses selectively at MECIII target sites on their distal tuft dendrites. Consistent with this disconnection, hTau^P301L^ reduced the proportion, spatial information content, and within-session reliability of CA1 place cells and impaired goal-directed learning of a fixed reward location. Putative BTSP events underlying place field formation were less frequent, and high-amplitude Ca^2+^ events were less often followed by a new place field, indicating weaker coupling of these events to plasticity. Because our viral approach produced no detectable transcellular tau propagation, our results suggest that mutant tau impairs computations across microcircuit components by uncoupling neural activity from plasticity during goal-directed behaviors.

## Introduction

Accumulation of hyperphosphorylated or misfolded forms of the microtubule-associated protein tau is a hallmark of many neurodegenerative diseases, including frontotemporal dementia (FTD) and Alzheimer’s disease (AD). In AD, the extent of tau pathology correlates more strongly with disease stage than amyloid pathology does, with tangle and neuron counts in CA1 and the entorhinal cortex accounting for most of the variance in cognitive status^1,2^, whereas the molecular properties of soluble tau are associated with the rate of clinical progression^3^. Tau pathology is thought to advance across connected neural circuits in a stereotyped sequence, with downstream regions affected after pathology advances in the source region, a progression widely attributed to age-dependent transcellular spread of the protein itself^4,5^. However, recent evidence indicates that tau can impair circuit function even in the absence of tangle pathology or transcellular spread^6,7^, yet the mechanisms underlying these changes remain largely unknown.

The entorhinal cortex is among the earliest cortical regions to show tau vulnerability in AD, followed by its major downstream target in hippocampal area CA1^1^. Transgenic mouse models expressing FTD-relevant tau mutations modify hippocampal activity patterns^8,9^, degrade entorhinal grid cell coding^10^, generate synapse loss^11^, and impair synaptic plasticity^11–13^. However, transgenic approaches typically fail to use human wild-type tau as a rigorous genetic control, do not account for off-target toxic insertion effects^14^, typically begin transgene expression when neuronal circuits are still maturing, and express tau in multiple cell types at once, so they cannot isolate how tau in one circuit node affects function at another or resolve cell-type-specific effects^15^.

The microcircuit connecting layer III of the medial entorhinal cortex (MECIII) to hippocampal CA1 functions to generate internal spatial representations of the external environment. CA1 place cells stably encode specific locations through a synaptic plasticity mechanism that requires direct MECIII input. MECIII input acts instructively, promoting place field formation at locations relevant to goal-directed behavior, such as a site associated with reward^16^. MECIII axons do so by evoking long-lasting, large-amplitude dendritic plateau potentials (“plateaus”) in CA1 pyramidal neurons^17–19^. A single plateau is sufficient to drive behavioral timescale synaptic plasticity (BTSP), which rapidly produces highly reliable place fields^20–23^. This architecture makes the MECIII-to-CA1 microcircuit an experimentally tractable setting in which to ask how mutant tau affects a learning-relevant form of plasticity.

Here, we restricted humanized tau (hTau) expression to MECIII neurons by combining an MECIII-specific Cre driver^24^ with new viral constructs expressing Cre-dependent wild-type hTau (hTau^WT^) or P301L mutant hTau (hTau^P301L^). Viral delivery allowed us to confine expression in space, time, and cell type and to compare hTau^P301L^ against hTau^WT^, a rigorous genetically matched control differing only by a single amino acid, expressed in the same restricted set of projection neurons. Our results show that within the MECIII-to-CA1 pathway, hTau^P301L^ expression selectively altered hTau protein-protein interactions with the actin cytoskeletal network, disrupted MECIII-to-CA1 synaptic connectivity, degraded CA1 place cell coding, reduced the frequency and efficacy of BTSP induction, and impaired goal-directed spatial learning. Because this viral strategy produces abnormal tau accumulation without neurofibrillary tangle pathology, a stage that precedes tangle formation in human AD^25^, and only rare neuron-to-neuron tau transfer at the ages studied^6,7,26,27^, these findings indicate that the functional effects of mutant tau propagate within a microcircuit first through synaptic disconnection and a reduced probability of engaging mechanisms of experience-dependent plasticity.

## Results

### Expression of hTau^P301L^ modifies protein-protein interactions and drives selective postsynaptic disconnection in area CA1

We modified previous recombinant AAV constructs^26^ by replacing the chicken β-actin promoter with the human synapsin promoter for consistent long-term expression, adding a FLAG epitope tag to the N-terminus of 0N4R hTau, and by placing the *EGFP-2a-hTau* coding sequence in the reverse orientation with parallel *loxP* sites to enable Cre-dependent expression (**Fig. 1A**). To drive expression selectively in MECIII neurons, we used either contralateral CA1 injections of AAVretro-Cre^28^ or mice expressing Cre recombinase under the pOxr1 promoter (hereafter referred to as MECIII-Cre mice^24^). As expected, this produced EGFP and FLAG labeling in MEC layer III somas and MECIII axons selectively within the *stratum lacunosum-moleculare* in hippocampal area CA1 (**Fig. 1B**). Because the FLAG tag is fused to hTau itself, whereas EGFP is translated as a separate polypeptide, FLAG immunolabeling reports the location of the hTau protein.

**Figure 1:**
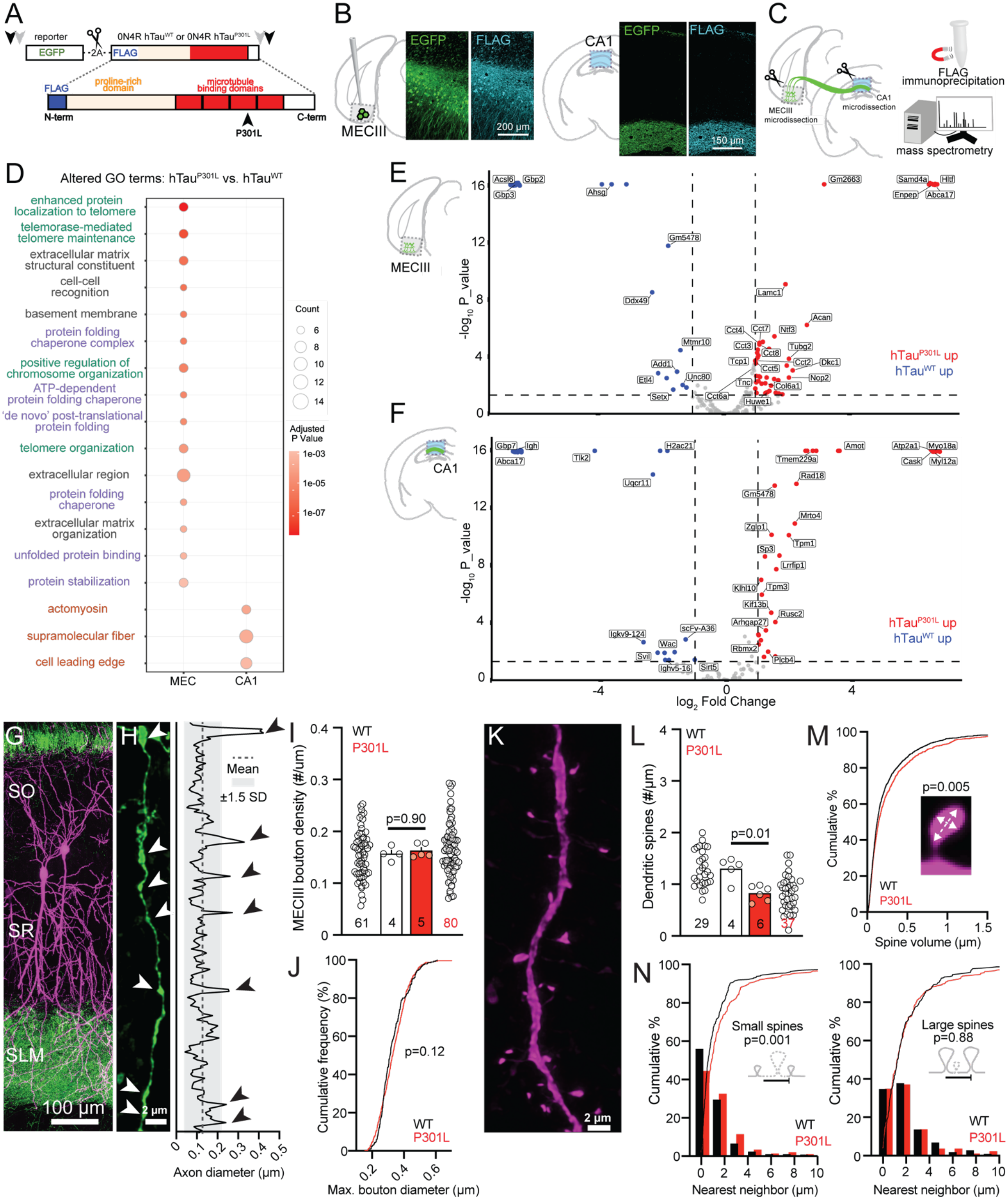
MECIII expression of hTau^P301L^ alters protein-protein interactions and synaptic connectivity in the MECIII-CA1 microcircuit. (A) Cre-dependent constructs that drive humanized tau expression in the 0N4R isoform as wild-type (hTau^WT^) or containing the P301L mutation (hTau^P301L^). (B) Injection into MECIII-Cre mice drives robust EGFP and FLAG_somatic hTau expression in the MEC and axonal hTau in CA1. (C) Microdissection and immunoisolation of somato-dendritic and axonal samples for mass spectrometry analysis of hTau binding partners. (D) Dot plot of altered GO terms from hTau^P301L^ vs. hTau^WT^ from the MEC and CA1 samples. (E-F) Volcano plots of individual proteins differentially identified in the MEC (E) and CA1 (F). (G) Reconstructions of MECIII:hTau axons (green) and postsynaptic CA1 pyramidal cells (magenta) were made; SO, *stratum oriens*; SR, *stratum radiatum*; SLM, *stratum lacunosum-moleculare*. (H) Putative boutons on individual axonal segments were identified by size relative to the small-diameter cable. (I) Putative bouton density did not differ between hTau^WT^- and hTau^P301L^-expressing axons (n = 141 axons from 9 mice; Mann-Whitney U test, p=0.90). (J) Maximum bouton size did not differ between hTau^WT^- and hTau^P301L^-expressing axons (KS test, p=0.12). (K) Individual dendritic segments were reconstructed from the tuft dendrites of CA1 pyramidal cells. (L) Dendritic spine density was reduced by ∼40% in branches receiving input from hTau^P301L^-expressing axons (n = 66 branches from 11 mice; Mann-Whitney U test, p = 0.017). (M) The remaining spine population shifted to larger spine head volumes (KS test, p=0.005). (N) Left: Nearest neighbor distances were larger between spines with small spine head volumes (1^st^ quartile, KS test, p=0.001). Right: Nearest neighbor distances were unchanged between spines with large spine head volumes (4^th^ quartile, KS test, p=0.88). For detailed statistical information, see **Table S3**.

We next coupled co-immunoprecipitation of FLAG-hTau protein complexes with tandem mass spectrometry (n=5-6 mice/group) to determine how hTau^P301L^ expression altered protein-protein interactions relative to hTau^WT^. After 8 weeks of expression in MECIII-Cre neurons, we microdissected the MEC site (containing the MECIII neuron somas and dendrites) separately from the CA1 site (containing exclusively axons from the MECIII neurons) and performed mass spectrometry. Relative to a mock and IgG control (see **Methods**), analysis of the MECIII site revealed 113 proteins interacting with hTau^WT^ and 129 proteins interacting with hTau^P301L^, with 27 proteins overlapping in the two datasets (**Fig. 1C; Fig. S1A**). 35.8% of the proteins identified in the MEC (77 of 215) have been implicated as hTau-binding proteins in past work^29–42^, 13.5% (29 of 215) additional proteins share a close homology to known hTau binding partners, and the rest are considered novel interactors of hTau (50.7%; 109 of 215). In CA1, we identified 70 proteins interacting with hTau^WT^ and 79 proteins associated with hTau^P301L^ relative to controls, with only 20 proteins shared across the two datasets (**Fig. S1A and Table S1**). In the CA1 dataset, approximately 28% of the identified proteins (36 of 129) were previously known, 11.6% shared a close relationship to a known binding partner (15 of 129), while the remaining 60.4% were novel proteins (78 of 129).

An over-representation analysis revealed that samples expressing hTau^WT^ in the MEC primarily interacted with proteins associated with immune function (e.g., response to interferon-beta, response to cytokine) and the actin cytoskeleton (e.g., postsynaptic actin cytoskeleton, actin, actin filament binding), while those enriched in hTau^P301L^’s MEC interactome were uniquely involved with nuclear functions (e.g., chromosome organization, DNA biosynthetic process, DNA repair) and protein folding (e.g., chaperone-mediated protein folding, de novo post-translational protein folding) (**Fig. 1D; Fig. S1B**). Interestingly, all subunits of the TriC/CCT complex, an essential chaperone complex responsible for the proper folding of actin and tubulin^43^, were bound exclusively by hTau^P301L^ in the MEC (**Fig. 1E, Table S2**). Like hTau^WT^ in the MEC, the primary GO terms associated with axonal hTau^WT^ protein within CA1 were related to immune responses (e.g., immunoglobulin media), while those from axons expressing hTau^P301L^ were strongly related to actin-based structural functions (e.g., actomyosin, actin cytoskeleton, actin filament bundle) (**Fig. S1**). Individual proteins with increased interactions with hTau^P301L^ in CA1 included Amot, Arpc5, Myh14, Myl12a, Myl12b, and Myo18a (**Fig. 1F**). Since a major binding target of hTau^P301L^ in the MEC was the TriC/CCT complex, and axonal hTau^P301L^ in CA1 interacts selectively with the F-actin-associated proteins Amot, Arpc5, Myh14, and Myo18a, these results suggest a potential mechanism by which the hTau^P301L^ mutation disrupts presynaptic function in CA1.

Because hTau^P301L^ interacted preferentially with regulators of the axonal actin cytoskeleton, we reasoned that it might alter MEC-to-CA1 synaptic connectivity. Therefore, we first reconstructed segments of individual axons from MECIII:hTau^WT^- and MECIII:hTau^P301L^-expressing neurons in the *stratum lacunosum-moleculare* of CA1 where MECIII axons form synapses (n=4 hTau^WT^ mice and 5 hTau^P301L^ mice; 141 total segments; **Fig. 1G-J, Fig. S2A**). For each axonal segment, we identified putative boutons by their morphology along the axonal cable as individual nodes >1.5 standard deviations from the mean cable diameter. Both the density of boutons and the distributions of their sizes were unchanged between hTau^WT^ and hTau^P301L^ (bouton density: two-tailed Mann-Whitney U test, p=0.90; bouton size distributions: two-tailed Kolmogorov-Smirnov test, p=0.12; **Fig. 1I-J**), indicating that the structural features of MECIII axon innervation of CA1 were unchanged by hTau^P301L^ expression.

We next asked whether MECIII:hTau^P301L^ expression altered the density of postsynaptic dendritic spine synapses on the distal dendrites of CA1 pyramidal cells. To sample the same set of neurons across hTau^WT^ and hTau^P301L^ mice, we used AAVretro-FlpO and FlpO-dependent tdTomato to label sparse subsets of CA1 projection neurons that target the frontal cortex (see **Methods**). In area CA1, we reconstructed dendritic segments from distal tuft, apical oblique, and basal dendrites (n=5 hTau^WT^ mice and 6 hTau^P301L^ mice; 192 total segments; **Fig. 1K-N, Fig. S2B-C**). Relative to hTau^WT^, MECIII expression of hTau^P301L^ produced an approximate 37% spine loss on the distal tuft dendritic branches of CA1 pyramidal cells (n=5 hTau^WT^ mice and 6 hTau^P301L^ mice, two-tailed Mann-Whitney U test, p=0.017; **Fig. 1L**). Such spine loss was selective for this dendritic compartment, as apical oblique and basal dendrites did not differ between MECIII:hTau^WT^ and MECIII:hTau^P301L^ (two-tailed Mann-Whitney U test, p=0.53 and p=0.93 for oblique and basal compartments; **Fig. S2C**). Thus, while bouton densities along hTau^WT^- and hTau^P301L^-expressing MECIII axons were unchanged, expression of MECIII:hTau^P301L^ drove excitatory synapse loss selectively on the tuft compartment where MECIII axons target postsynaptic CA1 pyramidal neurons.

Spine head morphology is a tight correlate of synapse strength^44^, and spine neck length controls spine electrical compartmentalization and cooperativity^45,46^. We reconstructed individual spine morphologies from the distal tuft dendrites to determine if these properties were altered between MECIII:hTau^WT^ and MECIII:hTau^P301L^ expression. Both spine head volumes and spine neck lengths were shifted right with MECIII:hTau^P301L^ expression (spine head volumes: two-tailed Kolmogorov-Smirnov test, p=0.005, **Fig. 1M**; neck lengths: two-tailed Kolmogorov-Smirnov test, p=0.0003, **Fig. S2B**), suggesting an overall population shift toward larger spine heads with longer spine necks. Using a nearest-neighbor approach, we examined the spatial clustering of dendritic spines along distal tuft branches and focused on spines with the smallest and largest spine head volumes (defined through a quartile analysis). Nearest-neighbor distances of small, but not large, spines increased with MECIII:hTau^P301L^ expression (smallest quartile: two-tailed Kolmogorov-Smirnov test, p=0.0015; largest quartile: Kolmogorov-Smirnov test, p=0.8833; **Fig. 1N**). Consistent with previous work^6,7,26,27^, we were unable to visualize FLAG-containing pyramidal cells in area CA1 of MECIII:hTau^WT^ or MECIII:hTau^P301L^ mice (**Fig. 1B**, data not shown), suggesting that the synapse changes occur independent of transcellular hTau propagation. Interestingly, both MECIII:hTau^WT^ and MECIII:hTau^P301L^ drove the selective formation of CLEC7A+ disease-associated microglia within the SLM of CA1, and this response was ∼50% greater for MECIII:hTau^P301L^ (**Fig. S2D**). Taken together, these data are each consistent with MECIII:hTau^P301L^ selectively reducing a population of small spines available for cooperative forms of dendritic integration and plasticity on the distal tuft dendrites of CA1 pyramidal cells^18,47^.

### MECIII:hTau^P301L^ impairs goal-directed learning

Connectivity between MECIII axons and CA1 pyramidal neurons is critical for the rapid formation of spatial representations during goal-directed spatial learning^48^. Therefore, to determine how MECIII:hTau^P301L^ expression affects spatial learning, we bilaterally injected Cre-dependent hTau^WT^ (n=14 mice) or hTau^P301L^ (n=19 mice) into the MEC of MECIII-Cre mice (**Fig. 2A**). After 8 weeks of expression, mice learned to obtain reward by licking within a fixed, 30-cm reward zone on a linear treadmill containing three distinct sets of somatosensory cues on the belt (**Fig. 2B**). Histological examination confirmed EGFP expression in MECIII neuron somata and labeling of their axons in CA1 *stratum lacunosum-moleculare*, which contains the distal apical tufts of CA1 pyramidal neurons, in all mice included (**Fig. 2C**). As mice completed increasing number of laps, both groups slowed and increased licking near the reward zone (representative examples in **Fig. 2D**). However, across the belt, the groups differed in licking but not in running: the mean spatial profile of running velocity did not differ significantly (group p = 0.069; group × position p = 0.76), whereas hTau^P301L^ mice licked more throughout the belt (group p = 4×10^-4^; group × position p = 0.19; two-way mixed ANOVA with permutation-based p values; **Fig. 2E**).

**Figure 2:**
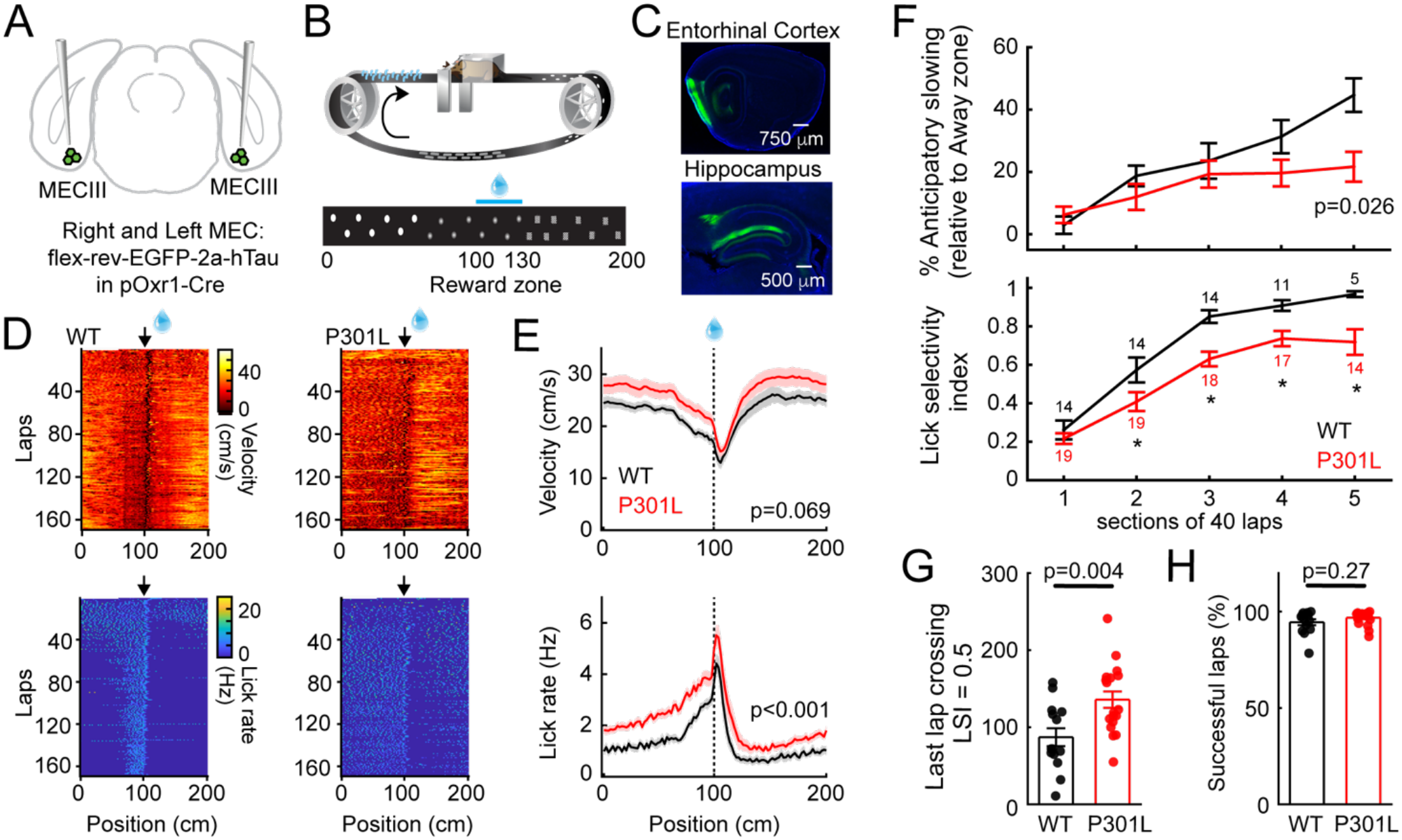
MECIII:hTau^P301L^ impairs learning of a fixed reward location. (A) Schematic of bilateral injection of Cre-dependent hTau^WT^ or hTau^P301L^ into the MEC of MECIII-Cre mice. (B) Head-fixed treadmill task, 8 weeks after tau expression. The 200-cm belt carries three distinct somatosensory cue sets; light-blue bar, fixed 30-cm reward zone. (C) Representative fluorescence images showing EGFP in MECIII neurons (top) and labeling of their axons in CA1 *stratum lacunosum-moleculare* (bottom). (D) Running velocity (top) and lick rate (bottom) vs. position across successive laps in representative hTau^WT^ (left) and hTau^P301L^ (right) mice. Each row represents one lap. Arrows indicate the beginning of the reward zone. (E) Mean velocity (top) and lick rate (bottom) vs. position in hTau^WT^ (black, n = 14 mice) and hTau^P301L^ (red, n = 19 mice) mice. Dotted line, reward location. Two-way mixed ANOVA (group × position, 10 spatial bins) with permutation-based p-values: velocity, group p = 0.069, group × position p = 0.76; lick rate, group p = 4×10^-4^, group × position p = 0.19. (F) Top: anticipatory slowing (% speed reduction in the 18 cm before the reward relative to the away zone) across sections of 40 laps. Mean ± SEM across mice. Linear mixed-effects model (group × section, mouse as random intercept): group p = 0.13, group × section p = 0.0013; hTau^P301L^ vs. hTau^WT^, section 5: p = 0.026 (FDR-corrected). Bottom: lick selectivity index (LSI) in successive sections of 40 laps. LSI compares licking within an 18-cm zone immediately preceding the reward zone with licking within an 18-cm away zone located 100 cm from the pre-reward zone. Numbers indicate the number of mice contributing to each section. Linear mixed-effects model (group × section, mouse as random intercept): group p = 7.6×10^-4^, group × section p = 0.032. *p < 0.05, P301L vs. WT (FDR-corrected post hoc comparisons; section 2, p = 0.022; section 3, p = 0.0022; section 4, p = 0.022; section 5, p = 0.0022). (G) Lap of the final crossing of the LSI threshold of 0.5. Welch’s t-test, p = 0.0043. (H) Percentage of laps in which mice successfully obtained reward. Mann-Whitney U test, p = 0.27. Black, hTau^WT^ (n=14 mice); red, hTau^P301L^ (n=19 mice). In G and H, bars show means and points represent individual mice. Data are shown as mean ± SEM. For detailed statistical information, see **Table S3**.

To examine how reward anticipation developed with experience, we quantified anticipatory slowing and the spatial lick selectivity in successive blocks of 40 laps. Both measures compared behavior in an 18-cm zone immediately preceding the reward zone with behavior in an 18-cm away zone located 100 cm from the pre-reward zone. Anticipatory slowing (i.e., the percentage decrease in velocity in the pre-reward zone relative to the away zone) increased with experience in both groups (section p = 9.3×10^-14^), but less so in hTau^P301L^ mice (group × section p = 0.0013; linear mixed-effects model). By section 5, slowing reached 22 ± 6% in hTau^P301L^ mice compared with 45 ± 9% in hTau^WT^ mice (mean ± SEM; p = 0.026, FDR-corrected; **Fig. 2F, top**). Similarly, the lick selectivity index (LSI; the normalized difference in licking between the pre-reward zone and an equally sized zone half a belt length away; 0 indicates no preference, 1 exclusive licking in the pre-reward zone) increased across training in both groups (section p = 1.1×10^-33^) but remained lower in hTau^P301L^ mice (group p = 7.6×10^-4^; group × section p = 0.032), reaching 0.72 ± 0.08 compared with 0.97 ± 0.03 in hTau^WT^ mice by section 5 (**Fig. 2F, bottom**). The final crossing of the LSI threshold of 0.5 also occurred later in hTau^P301L^ mice (48.7 laps later on average [95% CI 16.6, 80.9]; p = 0.0043, two-tailed Welch’s t-test; **Fig. 2G**), consistent also with delayed development of spatially selective licking. Both groups obtained reward on nearly all laps (median 96.6% in hTau^WT^ vs. 98.4% in hTau^P301L^ mice; p = 0.27, two-tailed Mann-Whitney U test; **Fig. 2H**), indicating that reduced anticipatory slowing and lick selectivity were not associated with reduced task engagement. Together, these findings suggest that MECIII:hTau^P301L^ expression delays learning of a reward location despite preserved reward collection.

### MECIII:hTau^P301L^ impairs CA1 spatial representation formation

Because learning of the reward location depends on the formation of hippocampal spatial representations^49,50^, we next examined whether MECIII:hTau^P301L^ expression altered the formation and organization of CA1 spatial representations. For these experiments, we expressed hTau^WT^ (n=10 mice) or hTau^P301L^ (n=8 mice) unilaterally in MECIII and, after 8 weeks of expression, performed two-photon Ca^2+^ imaging of GCaMP6f-expressing CA1 pyramidal neurons in the ipsilateral hippocampus during spatial learning (**Fig. 3A-C**). The mean spatial profiles of running velocity and licking did not differ significantly between the two groups in the unilaterally expressing imaging cohort (velocity p = 0.24; licking p = 0.066; **Fig. 3D**), although licking showed a nonsignificant trend toward higher rates in hTau^P301L^ mice, as in the behavioral cohort (**Fig. 2E**). Since these measures do not differ, the unilateral expression approach allowed examination of CA1 spatial coding in the absence of such large differences in behavioral performance.

**Figure 3:**
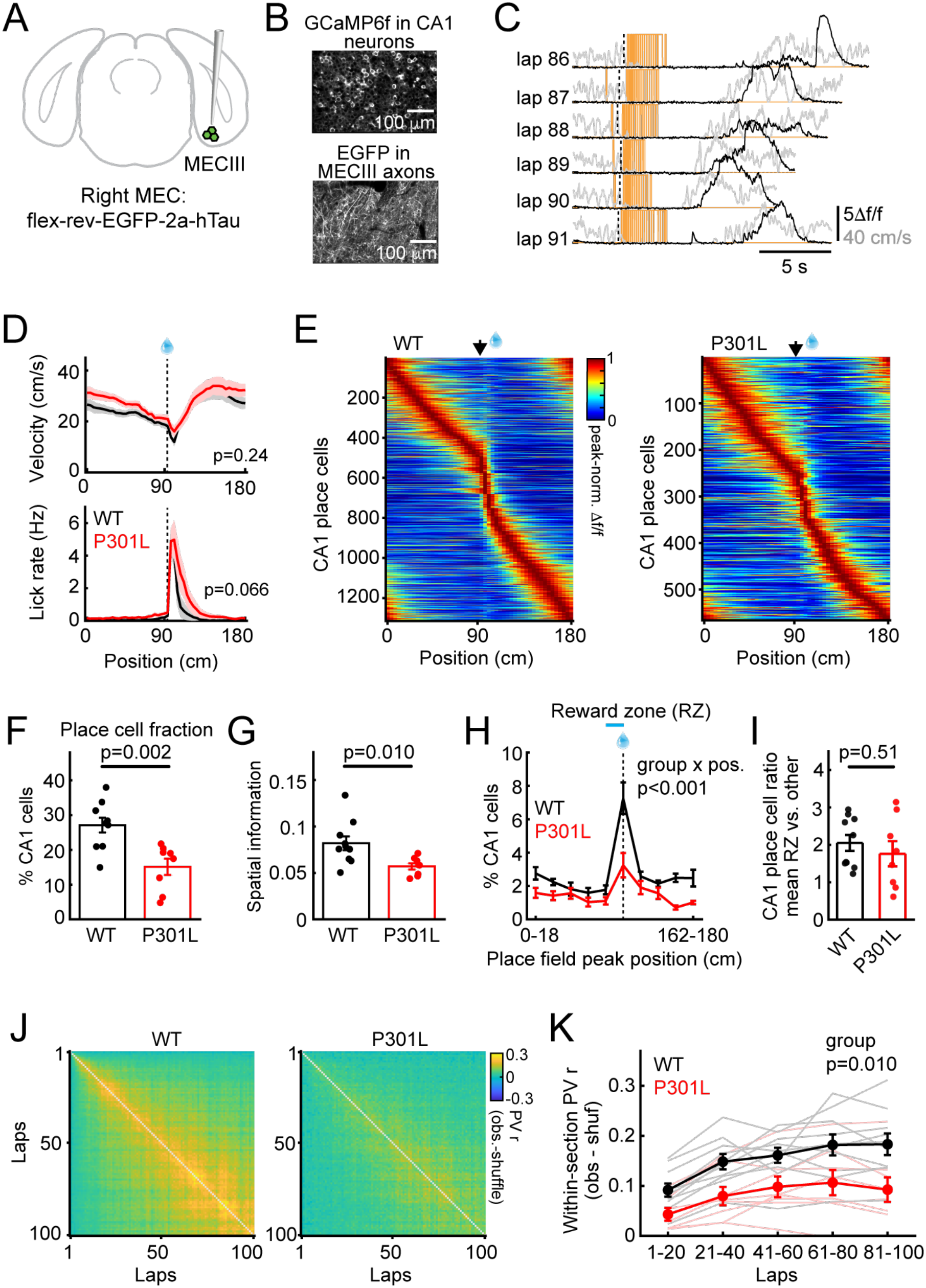
MECIII:hTau^P301L^ impairs CA1 spatial representation formation. (A) Schematic of unilateral MECIII viral injection in mice used for two-photon Ca^2+^ imaging in ipsilateral CA1 after 8 weeks of hTau^WT^ or hTau^P301L^ expression. (B) Representative two-photon images of GCaMP6f-expressing CA1 neurons in *stratum pyramidale* (top) and EGFP-labeled MECIII axons in *stratum lacunosum-moleculare* (bottom). (C) Example Ca^2+^ activity from a hTau^WT^ CA1 place cell across consecutive laps, together with running velocity, licking, and reward. (D) Mean spatial profiles of running velocity (top) and lick rate (bottom) in the imaging cohort. Dotted vertical lines indicate the reward location. Two-way mixed ANOVA (group × position, 10 spatial bins) with permutation-based p-values: velocity, group p = 0.24, group × position p = 0.42; lick rate, group p = 0.066, group × position p = 0.35. (E) Peak-normalized spatial activity maps of all identified CA1 place cells in hTau^WT^ (left) and hTau^P301L^ (right) mice, sorted by place field peak location. Arrows indicate the reward location. (F) Mean proportion of CA1 neurons classified as place cells per mouse. Welch’s t-test, p = 0.0017. (G) Mean spatial information content of CA1 place cells per mouse. Welch’s t-test, p = 0.010. (H) Distribution of place field peak locations, expressed as a percentage of all CA1 neurons in each spatial bin (18-cm bins). Linear mixed-effects model (group × position, mouse as random intercept): group p = 0.0016, group × position p = 5.0×10^-5^; P301L vs. WT (FDR-corrected): 90-108 cm, p = 4.4×10^-9^; 144-162 cm, p = 0.015; 162-180 cm, p = 0.048. (I) Ratio of the mean fraction of place cells per spatial bin in the reward zone, defined as ±18 cm around the reward location, to that in the remainder of the belt. Mann-Whitney U test, p = 0.51. (J) Lap-by-lap population vector (PV) correlation matrices for laps 1-100, averaged across hTau^WT^ (left) and hTau^P301L^ (right) mice. For each lap, the PV comprised the z-scored spatial activity profiles (50 bins) of all place cells, subsampled to the same cell number in every mouse. Values are the observed correlation minus the mean correlation after shuffling cell identities independently on each lap (observed−shuffle). Matrices were computed per mouse and then averaged. The diagonal is excluded (white). (K) Mean within-section PV correlation in 20-laps sections, calculated across all lap pairs within each section. Thin lines, individual mice; thick lines, mean ± SEM. Linear mixed-effects model (group × section, section as a linear trend, mouse as random intercept and slope): group p = 0.0097, section p = 1.5×10^-4^, group × section p = 0.20. All data were collected on the first day on the cued belt with a fixed reward location. hTau^WT^, n = 10 mice; hTau^P301L^, n = 8 mice. Black, hTau^WT^; red, hTau^P301L^. In F, G, I, and K (left), bars show means, and points represent individual mice. Data are shown as mean ± SEM. For detailed statistical information, see **Table S3**.

Spatially tuned CA1 neurons represented locations across the entire extent of the belt in both groups (**Fig. 3E**). However, hTau^P301L^ mice exhibited a significantly lower proportion of neurons classified as place cells (mean ± SEM; 15.1 ± 2.3% vs. 27.1 ± 2.1% in hTau^WT^ mice; p = 0.0017, two-tailed Welch’s t-test; **Fig. 3F**). Moreover, the spatial information content within neurons from hTau^P301L^ mice was significantly reduced (p = 0.010, two-tailed Welch’s t-test; **Fig. 3G**). The distribution of place field peak positions, expressed as a percentage of all recorded CA1 neurons, also differed between groups, with a smaller peak around the reward zone in hTau^P301L^ mice (group p = 0.0016; group × position p = 5.0×10^-5^; **Fig. 3H**). Nevertheless, in both groups the mean percentage of place cells per spatial bin was approximately twofold higher in the reward zone (defined as ±18 cm around the reward location for all imaging experiments) than in the remainder of the belt (ratio: 2.05 ± 0.21 in hTau^WT^ vs. 1.76 ± 0.34 in hTau^P301L^ mice; p = 0.51, Mann-Whitney U test; **Fig. 3I**). Thus, despite reduced recruitment of CA1 place cells, the remaining spatial representations retained a bias toward the reward location.

To assess the consistency of CA1 population representations across laps, we calculated population vector (PV) correlations between all pairs of laps. To compare mice with an equal amount of experience, we restricted this analysis to the first 100 laps, which all mice completed (**Fig. 3J**). To account for the lower number of place cells in hTau^P301L^ mice, we constructed PVs from equal numbers of randomly subsampled place cells per mouse, and corrected correlations by subtracting a cell-identity shuffle. Using this approach, we found that PV correlations were lower in hTau^P301L^ mice throughout the session (group p = 0.0097; **Fig. 3K**). Within-section PV correlation increased with experience in both groups (hTau^WT^, slope = 0.022 per 20 laps, p = 2.3×10^-4^; hTau^P301L^, slope = 0.012 per 20 laps, p = 0.029), and the rate of increase did not differ significantly between groups (group × section p = 0.20). Together, these findings indicate that MECIII:hTau^P301L^ expression reduced the recruitment, spatial information content, and within-session consistency of CA1 place cell representations while preserving their relative enrichment near reward.

### MECIII:hTau^P301L^ expression delays place cell formation and reduces lap-by-lap activity reliability

The reduced fraction of CA1 place cells and their impaired consistency in signaling spatial locations by MEC:hTau^P301L^ led us to examine the formation of individual place cells during the session and their capacity to reliably encode spatial location across subsequent laps. Spatial activity maps showed localized place fields in both groups, with variability in their time of appearance and subsequent activity (**Fig. 4A**). Overall, place fields formed more slowly in hTau^P301L^ mice (**Fig. 4B**). Thus, the lap number by which 50% of the ultimately identified place cells had appeared was significantly greater in hTau^P301L^ mice than in hTau^WT^ controls (mean ± SEM; lap 43.8 ± 4.2 vs. 24.9 ± 4.7; p = 0.0083, two-tailed Welch’s t-test; **Fig. 4C**), indicating delayed recruitment of the place cell population during spatial learning on the belt. Place field activity amplitude was significantly lower in hTau^P301L^ mice (0.34 ± 0.02 vs. 0.47 ± 0.03 Δf/f; p = 0.0014, two-tailed Mann-Whitney U test), but this difference was no longer significant when the analysis was restricted to laps containing significant Ca^2+^ activity (0.52 ± 0.04 vs. 0.57 ± 0.03 Δf/f; p = 0.32; **Fig. 4D**). This pattern held across the belt (all laps, group p = 0.015, group × position p = 0.74; active laps, group p = 0.52; **Fig. S3**). These results suggest that place cells in hTau^P301L^ mice generate Ca^2+^ events of regular amplitude but do so less reliably across laps.

**Figure 4:**
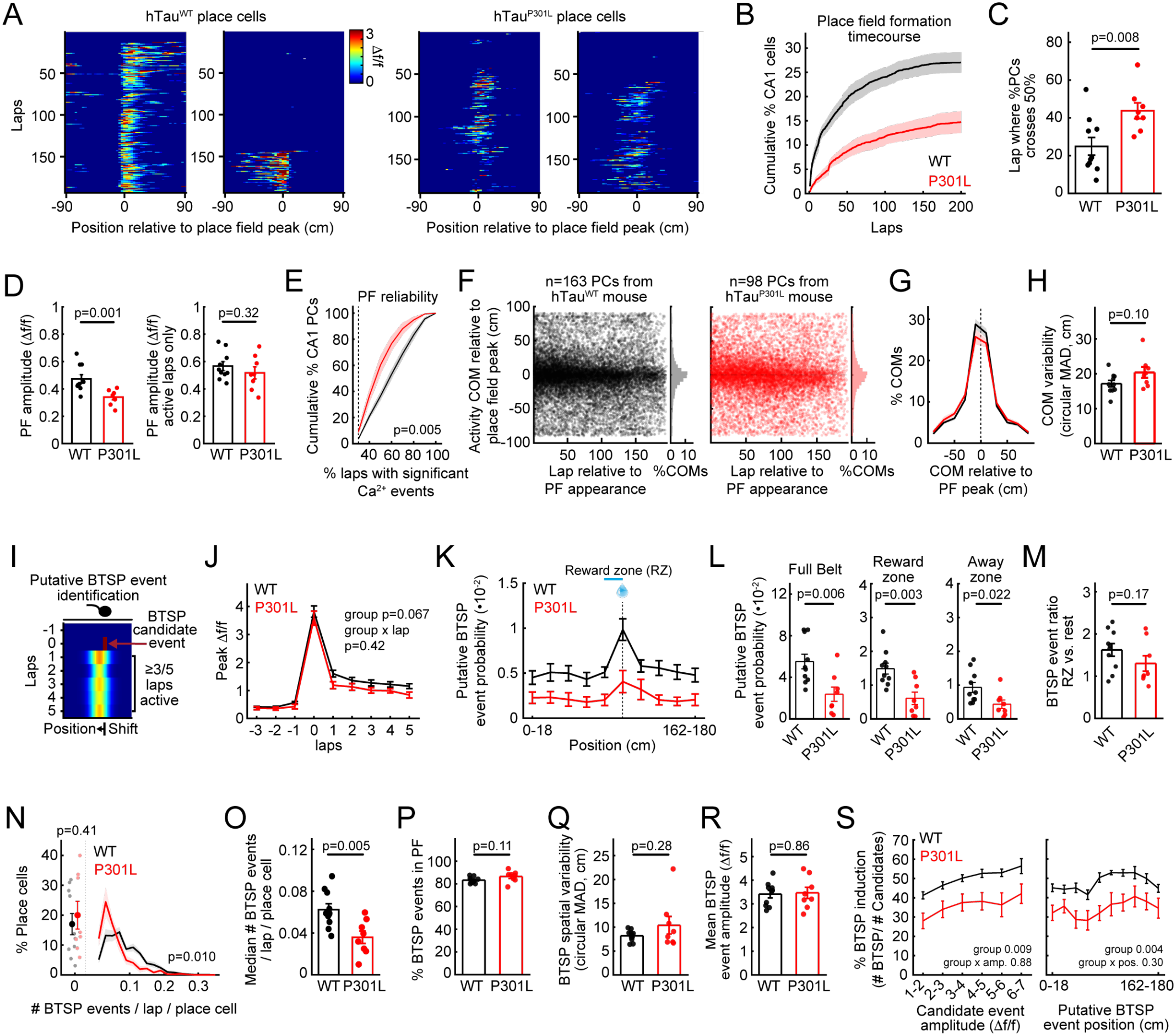
MECIII:hTau^P301L^ expression reduces place field formation and BTSP-like plasticity in CA1. (A) Lap-by-lap activity (Δf/f) of four example place cells, two from hTau^WT^ (left) and two from hTau^P301L^ (right) mice, aligned to the place field peak. (B) Time course of place field formation. (C) Lap at which the cumulative percentage of place cells (PCs) reached 50%. Welch’s t-test, p = 0.0083. (D) Place field (PF) amplitude, defined as the peak of the lap-averaged Δf/f profile, across all laps (left) and across active laps only (right). Mann-Whitney U test: all laps, p = 0.0014; active laps, p = 0.32. (E) Cumulative distribution of PF reliability, defined as the percentage of laps with significant Ca^2+^ events within the PF. Dotted line, 33% reliability threshold for PF identification. Exact permutation test on per-mouse distributions (total variation distance, mouse labels permuted), p = 0.0053. (F) Lap-by-lap activity center of mass (COM) relative to the PF peak, vs. lap relative to PF appearance, for all PCs from a representative hTau^WT^ (left; n = 163 PCs) and hTau^P301L^ (right; n = 98 PCs) mouse. Histograms (right) show the COM distributions. (G) COM distributions relative to the PF peak. (H) Variability of lap-by-lap COM positions (circular median absolute deviation, MAD). Welch’s t-test, p = 0.10. (I) Schematic of putative BTSP event identification (see **Methods**). (J-M) Analyses include all CA1 cells meeting the criteria for BTSP candidate event detection (see I and **Methods**). (J) Peak Δf/f on laps relative to the putative BTSP event (lap 0). Two-way repeated-measures ANOVA (group × lap, Greenhouse-Geisser corrected): group p = 0.067, group × lap p = 0.42. (K) Probability of putative BTSP events vs. position along the belt (18-cm bins). Blue bar, reward zone (RZ, ±18 cm). (L) Probability of putative BTSP events across the full belt (left), in the RZ (middle), and in an equally sized away zone (AZ) located 90 cm from the RZ (right). Welch’s t-tests: full belt, p = 0.0058; RZ, p = 0.0027; AZ, p = 0.022. (M) Ratio of putative BTSP event probability in the RZ to that in the rest of the belt. Mann-Whitney U test, p = 0.17. (N-S) Analyses include all PCs. (N) Distribution of the number of putative BTSP events per lap per PC. Exact permutation test on per-mouse distributions, p = 0.0098. Inset, percentage of PCs without putative BTSP events in individual mice; Mann-Whitney U test, p = 0.41. (O) Median number of putative BTSP events per lap per PC. Welch’s t-test, p = 0.0053. (P) Percentage of putative BTSP events located within the PF. Welch’s t-test, p = 0.11. (Q) Spatial variability of putative BTSP event locations (circular MAD). Welch’s t-test, p = 0.28. (R) Mean amplitude of putative BTSP events. Welch’s t-test, p = 0.86. (S) Percentage of candidate events that were classified as putative BTSP events vs. candidate event amplitude (left; 6 bins, 1-7 Δf/f) and position (right; 10 bins of 18 cm). Linear mixed-effects models (group × amplitude or group × position, mouse as random intercept): amplitude, group p = 0.0089, group × amplitude p = 0.88; position, group p = 0.0043, group × position p = 0.30. All data were collected on the first day on the cued belt with a fixed reward location. hTau^WT^, n = 10 mice; hTau^P301L^, n = 8 mice. Black, hTau^WT^; red, hTau^P301L^. Lines and bars show means ± SEM across mice; points represent individual mice. For detailed statistical information, see **Table S3.**

Consistent with this notion, we found that the distribution of the percentage of laps containing significant Ca^2+^ events was reduced in hTau^P301L^ mice (p = 0.0053, exact permutation test; **Fig. 4E**). Importantly, running-associated Ca^2+^ event amplitudes did not differ between groups among active cells and place cells, either on a cued belt with a fixed reward (place cells, p = 0.69; active cells, p = 0.71) or, under a separate task condition with a blank belt without any cues attached and with rewards delivered at random locations (place cells, p = 0.62; active cells, p = 0.53; Welch’s t-tests; **Fig. S4**). To determine whether the reduced reliability was associated with greater variability in the spatial location of activity, we measured the lap-specific activity center of mass (COM) relative to each cell’s place field peak. Overlaying lap-specific activity COMs from all place cells in two example mice, one from each group, showed activity concentrated near the corresponding place field peaks (**Fig. 4F**). Accordingly, the distributions of distances between each lap’s activity COM and the corresponding place-field peak overlapped substantially between groups (**Fig. 4G**). Quantifying spatial variability as the circular median absolute deviation of the activity COMs per mouse, we found no significant group difference (20.4 ± 1.6 vs. 17.2 ± 0.9 cm; p = 0.10, two-tailed Welch’s t-test; **Fig. 4H**). Thus, MECIII:hTau^P301L^ expression delayed place cell formation and reduced the reliability of subsequent activity without a detectable increase in its spatial variability. Because reduced lap-by-lap reliability lowers the contrast between in-field and mean activity, the reduced spatial information content of these place cells (**Fig. 3G**) is likely to reflect their intermittent activity rather than imprecise spatial tuning.

### MECIII:hTau^P301L^ expression reduces the incidence of putative BTSP events during learning

We next examined whether delayed place cell emergence and the reduction of reliable activity were accompanied by changes in behavioral timescale synaptic plasticity (BTSP). To that end, we identified putative BTSP events using signatures derived from prior whole-cell recording^20,51^ and Ca^2+^ imaging studies^22,52–59^, including the distinctively high-amplitude GCaMP6f transients that whole-cell recordings have linked to BTSP induction^57^. Specifically, we defined imaging-identified putative BTSP events as large Ca^2+^ transients with amplitudes in the top 10% of each cell’s event-amplitude distribution (at least >1Δf/f, hereafter referred to as “BTSP candidate events”), followed by backward-shifted spatial activity on at least three of the next five laps (**Fig. 4I**, see **Methods**). Ca^2+^ activity aligned to the first putative BTSP event, in cells with at least one such event, did not differ significantly between groups across the peri-event period (group p = 0.067; group × lap p = 0.42; **Fig. 4J**), indicating that the magnitude and time course of the immediate activity change following a qualifying event were comparable in the two groups. To assess the incidence and spatial distribution of putative BTSP events, we next quantified all putative BTSP events across all active cells during the first 100 laps. We restricted our analysis to these laps, which all mice completed, to ensure that hTau^WT^ and hTau^P301L^ mice were compared at an equal amount of experience. This was also important because BTSP probability declines with experience under control conditions^52,56,60^, which we confirmed in hTau^WT^ mice (laps 91-100 vs. 1-10, -3.0×10^-2^ [95% CI −4.1×10^-2^, −2.0×10^-2^]; p = 1.7×10^-7^; **Fig. S5**). Using this approach, we found that putative BTSP event probability was lower in hTau^P301L^ mice across the belt, with a smaller peak near the reward location (**Fig. 4K, Fig. S5**). Quantification confirmed significantly lower probabilities of putative BTSP events across the full belt (2.4 ± 0.7 vs. 5.5 ± 0.7 × 10^-2^; p = 0.0058, two-tailed Welch’s t-test) and within both the reward zone, defined as ±18 cm around the reward location (0.6 ± 0.2 vs. 1.5 ± 0.2 ×10^-2^; p = 0.0027), and an equally sized away zone (AZ) centered 90 cm from the reward location (0.4 ± 0.1 vs. 0.9 ± 0.1 × 10^-2^; p = 0.022; **Fig. 4L**). However, the ratio of event probability in the reward zone to that in the remainder of the belt did not differ significantly between groups (p = 0.17, two-tailed Mann-Whitney U test; **Fig. 4M**). Thus, similar to the preserved relative enrichment of place cells near reward (**Fig. 3I**), the overall reduction in putative BTSP event probability was not accompanied by a detectable change in relative enrichment of these events at the reward zone. The decrease in putative BTSP event probability was robust, as it was present when the analysis was restricted to place cells (full belt, 3.9 ± 0.8 vs. 7.4 ± 0.7 × 10^-2^, p = 0.0066; RZ, p = 0.0047; AZ, p = 0.041; two-tailed Welch’s t-tests; **Fig. S6A-B**). The reduced putative BTSP event probability in hTau^P301L^ mice was also robust to our threshold criterion, as thresholds of 5% or 15% yielded comparable results, whereas the peri-event amplitude comparison was borderline (**Fig. S7**).

We next restricted our analysis to identified place cells to examine whether reduced event incidence could also be found in neurons that acquired spatial selectivity. The fraction of place cells with no putative BTSP event did not differ significantly between groups (p = 0.41, two-tailed Mann-Whitney U test). However, the distribution of putative BTSP event rates after place field emergence was shifted toward lower values in hTau^P301L^ mice (p = 0.0098, exact permutation test; **Fig. 4N**), and the median event rate per place cell was significantly reduced (0.036 ± 0.006 vs. 0.062 ± 0.006 events per lap; p = 0.0053, two-tailed Welch’s t-test; **Fig. 4O**). In contrast, the properties of individual putative BTSP events appeared preserved in hTau^P301L^ mice: most events occurred within the place field in both groups (86.5 ± 1.7% vs. 83.2 ± 0.9%; p = 0.11, two-tailed Welch’s t-test; **Fig. 4P**), their spatial variability was similar (10.4 ± 1.8 vs. 8.2 ± 0.4 cm; p = 0.28; **Fig. 4Q**), and their amplitude did not differ (3.47 ± 0.24 vs. 3.41 ± 0.16 Δf/f; p = 0.86; **Fig. 4R**).

Last, we restricted our analyses to amplitude-matched events (i.e., BTSP candidate events) that occurred in CA1 place cells to determine if events of similar sizes were equally likely to generate the cellular signatures of BTSP (i.e., backward-shifted activity and activity across 3 of the subsequent 5 laps). We found that the fraction of candidate events meeting these criteria was significantly lower in hTau^P301L^ mice across candidate event amplitude bins, with no significant group × amplitude interaction (group p = 0.0089; group × amplitude p = 0.88; **Fig. 4S, left**). This fraction was also lower across spatial locations, with no significant group × position interaction (group p = 0.0043; group × position p = 0.30; **Fig. 4S, right**). Thus, even when candidate events had matched amplitudes and were located at the same belt position, CA1 neurons were less likely to generate the signatures associated with BTSP induction in hTau^P301L^ mice. Together, these data suggest that MECIII:hTau^P301L^ expression reduces the frequency of putative BTSP events and decouples these events from the generation of BTSP in postsynaptic CA1 neurons.

## Discussion

Despite significant recent progress^9,11,39,61^, the mechanisms by which tau disruption impairs microcircuit computations remain poorly understood. This is a critical issue because tau has been implicated in numerous neurodegenerative diseases. Here, we paired a cell type-specific tau expression strategy with mass spectrometry, synaptic reconstructions, two-photon Ca^2+^ imaging, and spatial learning assessment to interrogate how MECIII:hTau^P301L^ expression impacts the known computations performed across the MECIII-CA1 microcircuit. Outside the EC, CA1 is the principal projection of MECIII neurons, which send only a weaker collateral to the basolateral amygdala^28^. Because both constructs were delivered identically to the same neurons, differences between hTau^P301L^ and hTau^WT^ could be isolated to the single amino acid substitution. Together, our observations support a model in which presynaptic MECIII:hTau^P301L^ degrades synaptic connectivity in CA1, reduces the recruitment of the dendritic plateaus that trigger BTSP, and impairs the formation and reinforcement of task-relevant, experience-dependent hippocampal representations that support goal-directed learning^49,50^.

hTau^P301L^-mediated changes in the hTau interactome provide candidate molecular mechanisms for synaptic disruption. Within MECIII axons in CA1, hTau^P301L^ showed increased association with proteins involved in actin-based transport, cytoskeletal organization, and actin polymerization. These changes were complementary to, yet distinct from, the changes in the somatic compartment of the same neurons, indicating that the consequences of the P301L substitution depend on subcellular location^62^.

Because axonal actin controls synaptic vesicle pool organization, release, and recycling, and because abnormal actin organization has been implicated in tau-mediated dysfunction and degeneration^63–65^, the altered associations with controllers of actin folding at the soma and of filament dynamics in the axon (e.g., Arpc5) may first compromise the actin-dependent organization of entorhinal presynaptic terminals^66^.

Our reconstructions revealed no signs of axon degeneration or change in the density of putative boutons along distal MECIII axons, although bouton density is not equivalent to synapse number and does not identify the postsynaptic target. In contrast, MECIII:hTau^P301L^ expression was associated with a robust and selective loss of dendritic spines on CA1 tuft dendrites. Because hTau was expressed only in MECIII neurons and no FLAG-labeled hTau+ neurons were detected in CA1, this spine loss is unlikely to reflect a direct action of hTau^P301L^ protein within CA1 pyramidal cells and may instead arise from the presynaptic deficit implied by the axonal interactome. The remaining spines had larger head volumes, longer necks, and were farther apart along the branch, suggesting a failure to maintain a population of small spines. Small spines show a greater propensity for plasticity^67,68^, and across-spine cooperation and plasticity are constrained by the distance between synapses^28,45,46,69^. Thus, reorganization driven by MECIII:hTau^P301L^ is expected to reduce the clustered, cooperative tuft input required for local nonlinear integration^18,70^, without necessarily altering the information content received by CA1 dendrites. Because non-linear dendritic events, such as plateaus, depend on strong, spatially convergent depolarization of tuft dendrites^18,70^, our data suggest a model in which fewer and more widely spaced MECIII synaptic inputs cross the plateau threshold less often, predicting fewer BTSP events and fewer reliably formed place fields.

Consistent with these predictions, mice expressing MECIII:hTau^P301L^ had fewer place cells, and the remaining place cells formed later during learning and had less reliable spatial activity. Yet the deficit was not a general degradation of the CA1 spatial representation: on laps in which place cells were active, the spatial precision of place cells was similar, indicating that the reduced spatial information content reflects unreliable activity rather than degraded tuning. Moreover, Ca^2+^ event amplitudes were unchanged, putative BTSP events remained confined to the place field with normal spatial variability, and place cells relatively overrepresented the reward location, which depends on MECIII input^48^. In contrast, MECIII:hTau^P301L^ changed the frequency at which plasticity-inducing events occurred and how effectively they drove BTSP: events consistent with BTSP were less frequent across the belt and recurred less often after place field emergence, and high-amplitude candidate events were less likely to generate the signature characteristics of BTSP even when matched for amplitude and track position. Although somatic Ca^2+^ imaging does not provide event-by-event electrophysiological ground truth, we applied our BTSP detection criteria identically to both groups, and measures that do not depend on event classification (e.g., the number of place cells and the lap at which they emerged) support the same conclusion. Other routes to this phenotype remain possible, including changes in dendrite-targeting inhibition^47,60,71,72^, but our data implicate plateaus because the information MECIII conveys appears intact, yet putative BTSP events were less frequent and large events were less often followed by place field formation. It is worth noting that, even in wild-type animals, the factors that govern why some plateaus are followed by place field formation and others are not are incompletely understood; that this conversion is reduced when MECIII synapses are perturbed suggests the input itself is one of its determinants.

Behavior was assessed in a separate cohort expressing hTau^WT^ or hTau^P301L^ bilaterally, as bilateral manipulations have been used to reveal behavioral effects in this task^49^; consistent with this, running and licking profiles were unchanged in the unilaterally expressing imaging cohort (Fig. 3D). In these mice, spatially selective licking emerged later in hTau^P301L^ animals and over a number of laps similar to the delay in place field formation from the imaging cohort. Because the two measures come from different animals, this correspondence cannot establish a within-animal relationship, but it indicates that the delays in building stable CA1 representations and in exhibiting learned spatial behavior unfold on comparable timescales. Notably, hTau^P301L^ mice licked throughout the belt and did not restrict their licking to the reward, yet obtained rewards on nearly all laps, indicating imprecise spatial knowledge rather than reduced motivation or disengagement from the task.

It is worth noting that entorhinal spatial coding is itself vulnerable to tau: in EC-tau mice, mature tangles in aged animals (∼30 mos.) are accompanied by loss of excitatory MEC neurons, destabilized grid fields, and reduced grid periodicity^10^. A dissociation between preserved spatial tuning and failed circuit-level function also occurs in amyloid models of AD: in an amyloid precursor protein knock-in model, CA1 place cells showed only mildly diminished tuning while their remapping failed and grid cell coding in MEC was more severely impaired^73^. In combined amyloid-tau models, CA1 spatial representations were likewise impaired^74^, and CA1 burst firing during spontaneous activity in awake mice was reduced^9^. Our manipulation, however, acts much earlier, i.e., eight weeks of expression in young adult mice, with tau confined to a defined presynaptic population and in the absence of amyloid pathology. This early deficit suggests that the decoupling of entorhinal input from the adaptive plasticity responses in CA1 may precede degradation of the entorhinal spatial code itself.

The absence of FLAG-labeled hTau in CA1 we observed is consistent with the low rate of neuron-to-neuron transfer reported for a very similar AAV strategy^26^: in young adult mice, fewer than 1% of transduced neurons give rise to a recipient neuron over 12 weeks, and recipient neurons do not acquire misfolded tau. Although our constructs differ in several aspects, transfer at these ages is too infrequent to account for the circuit-wide changes we observed (e.g., 50% loss of place cells in CA1). The functional effects of hTau^P301L^ may therefore propagate through structural synaptic disconnection and the decoupling of synaptic activity from plasticity during goal-directed behavior. Consistent with this, mutant tau expression in the anterodorsal thalamus disrupts spatial signaling and alters navigation during early learning without detectable transsynaptic spread^6^. Although the P301L variant is causally associated with FTD, the circuit it disrupts here is among the earliest affected in AD; whether the dysregulated wild-type tau of sporadic AD impairs connectivity and plasticity in the same way remains to be determined.

Several limitations should be noted. Our viral strategy likely involves molecular competition between endogenous mouse tau and the overexpressed humanized protein, although comparison with hTau^WT^ isolates the effect of the P301L substitution. Because we examined a single time point, the onset and trajectory of changes in synapses, plasticity, and cognition remain to be determined. And because we did not manipulate BTSP independently of hTau expression, we cannot exclude a route to the learning delay that does not run through place field formation. Future work should focus on restoring entorhinal recruitment of the CA1 dendritic processes that trigger BTSP, with the goal of rescuing the reliability of CA1 representations and the associated learning deficits.

## Acknowledgements

We thank Dr. Gina Turrigiano for valuable discussions of the manuscript and Francisco Mello for technical assistance, and we acknowledge the Brandeis University Light Microscopy Core Facility (RRID: SCR_025892). We also thank Drs. Brian Hoffman and Tim Stodola at the Mass Spectrometry and Protein Chemistry core service and all members of the Genetic Engineering Technologies group at The Jackson Laboratory. This work was supported by the National Institutes of Health DP2 MH136393 (CG); the Pew Foundation (CG); the McKnight Foundation Neuroscience Scholar Award (CG); and the Director’s Innovation Fund at The Jackson Laboratory (EBB).

## METHODS

All experiments were performed according to methods approved by the Institutional Animal Care and Use Committees at JAX (AUS 25-093) and at Brandeis University (Protocols 22022 & 25001).

### AAV Production

To facilitate creation of AAV.hSYN.FLEX plasmids encoding EGFP-2A-Tau, synthetic DNA fragments encoding EGFP-T2A-Tau (0N4R variant) were synthesized by Twist Bioscience (South San Francisco, CA). All plasmid production was done in NEB Stable *E. coli* (New England Biolabs, Beverly, MA) at 30°C. To create Cre-dependent versions of hSYN.EGFP-T2A-Tau plasmids, *in vitro* Cre recombinase reactions (New England Biolabs, Beverly, MA) were performed using the hSYN.FLEX.EGFP-T2A-EGFP plasmids with the manufacturer’s recommended protocols. Resulting plasmids were transformed into NEB Stable *E. coli,* and resulting colonies were screened by PCR for correct orientation and further characterized by sequencing to confirm correct LoxP/Lox2272 recombination.

AAV2/1 particles were produced by triple-transfection in AAV-293 HEK cells (Agilent) using JetOptimus (Polyplus, France). pAAV2/1 (Addgene plasmid #112862) and pAdDeltaF6 (Addgene plasmid #112867) plasmids were obtained from UPenn Vector Core (Philadelphia, PA). Following transfection, the medium was changed to low-serum-containing medium and was collected at 48 hrs. The medium was replaced, and cells and medium were collected together at 72 hrs. Cells were pelleted and subjected to multiple freeze-thaw cycles in ‘Gradient buffer’ (10 mM Tris-HCl pH7.6, 150 mM NaCl, 10 mM MgCl2). Following treatment with benzonase (E1014, Millipore Sigma) for 30 min at 37°C, AAV particles in clarified supernatant were precipitated by addition of PEG-8000/NaCl to a final concentration of 8% PEG-8000/0.5M NaCl, incubated on ice for 1 hr, and pelleted at 3500 × g. Precipitated AAVs were resuspended in gradient buffer and combined with cellular lysate. After clarification, AAV solutions were loaded onto iodixanol gradients and centrifuged in a Thermo F50L rotor @ 48,000 RPM for 2 hrs at 18C. AAVs were recovered from the 40% iodixanol gradient. Buffer exchange (to 1X Hanks buffered saline/0.001% Pluronic F-68) and concentration were performed using Amicon 100 kD cutoff centrifugal filters with three buffer exchanges. Concentrated viruses were aliquoted to low-binding tubes and stored at -80 °C. Titration was performed by dPCR (Qiagen) using primer/probe against ITRs.

### Surgery: Proteomics and Synapse reconstructions

Surgeries for synapse reconstructions and proteomics were performed on either sex of adult (age range of 2.6-8.8 mo.-old, 6.9 ± 0.46; n=22 mice) in pOxr1-Cre mice^24^ (JAX, #030484). For the proteomics, an additional cohort of B6 mice (age range of 7.3 mo., n=4 mice) was used as IgG controls. Mice were housed in a regular light/dark cycle facility (12 hours light/12 hours dark) maintained at 50% humidity and 21°C. Surgeries were performed as previously described^75^. Viruses encoding hTau^WT^ or hTau^P301L^ (AAV2/1.Syn.FLEX.EGFP-T2A-hTau^WT^, JAX, 1-3×10^12^; AAV2/1.Syn.FLEX.EGFP-T2A-hTau^P301L^, JAX, 1-3×10^12^) were injected into the MEC (4700-5000 µm AP, 3400-3700 µm ML & 1700, 1400, 1100 µm DV and 4700-5000 µm AP, 3600-4000 µm ML and 1700, 1400, 1100 µm DV), with 50 nL delivered at each site. To label CA1 projection neurons, AAVretroFlpO (1-3×10^12^; 50 nL) was injected into the IL cortex (+1750 µm AP, 900 µm ML, and 2400 µm DV at a 15° angle) and AAV2/1.Syn.FRT.tdTomato (2×10^12^; 50 nL at each site) was injected into CA1 (3400 µm AP, 3400 µm ML, and 2750, 2500, and 2250 µm DV). Virus injections were performed using a microinjector (Nanoject II, Drummond) fitted with a pulled glass pipette trimmed and beveled to a tip diameter of 25-35 µm. Pipettes were backfilled with mineral oil (Sigma), and virus was loaded by retracting the injector plunger. The injector was positioned using a micromanipulator (MP-285A, Sutter Instruments). A 0.5-mm-diameter craniotomy was made at each injection site. Mice were given saline, Ethiqa (1.3mg/ml; 0.01ml/10g body weight), and Carprofen (0.5 mg/ml; 0.1ml/10g body weight) to facilitate recovery, and were returned to the colony once they resembled naive mice.

### Surgery: Behavior and two-photon imaging

Surgeries for behavioral/two-photon Ca^2+^ imaging experiments were performed on adult mice of either sex (age range of 2.5 -5.5 mo.-old; 3.3 ± 0.08; mean ± SEM) pOxr1-Cre ^24^ (n=45, JAX, #030484) or pOxr1-Cre:GP5.17^76^ (n=9, JAX, #025393) mice (referred to as MECIII-Cre or MECIII:GP5.17 mice in the manuscript). Mice were housed in a reverse light cycle facility (12 hours dark/12 hours light) maintained at 30-50% humidity and 21°C. Surgeries were performed using stereotactic methods while mice were kept under deep isoflurane anesthesia (4% induction for 4 min, then 2-3% maintenance). After local antisepsis and topical anesthesia, the scalp was removed, the skull was cleaned and leveled, and the relevant injection and window locations were marked. Mice underwent one of three surgical protocols, depending on the experimental cohort. In one cohort, virus encoding hTau^WT^ or hTau^P301L^ (AAV2/1.Syn.FLEX.EGFP-T2A-hTau^WT^, JAX, 1-3×10^12^; AAV2/1.Syn.FLEX.EGFP-T2A-hTau^P301L^, JAX, 1-3×10^12^) was injected into the right medial entorhinal cortex layer (MEC), followed by ipsilateral hippocampal window implantation during the same surgery. In the second cohort, mice initially received right MEC injections of virus encoding hTau^WT^ or hTau^P301L^. Four weeks later, GCaMP6f virus (AAV2/1.Syn.GCaMP6f.WPRE.SV40 (Addgene, #100837, titer: 1-3×10^12^) was ipsilaterally injected into dorsal CA1, followed by ipsilateral hippocampal window implantation. Mice in the behavioral cohort received bilateral MEC injections of virus encoding hTau^WT^ or hTau^P301L^. Virus injections were performed using a microinjector (Nanoject II, Drummond) fitted with a pulled glass pipette trimmed and beveled to a tip diameter of 25-35 µm. Pipettes were backfilled with mineral oil (Sigma), and virus was loaded by retracting the injector plunger. The injector was positioned using a micromanipulator (MP-285A, Sutter Instruments). A 0.5-mm-diameter craniotomy was made at each injection site. The following injection coordinates were used: 1) MEC: 4700-5000 µm AP, 3400-3700 µm ML & 1700, 1400, 1100 µm DV and 4700-5000 µm AP, 3600-4000 µm ML and 1700, 1400, 1100 µm DV; 2) dorsal CA1: 2150 µm AP, 1900 µm ML, 1200-1300 µm & 1000-1050 µm DV and 2350 µm AP, 2300 µm ML, 1200-1300 µm & 1000-1050 µm DV. At each site, 46 nL (CA1) or 96 nL (MEC) of virus dilution was delivered. For hippocampal window implantation, a 3-mm-diameter craniotomy was centered on the two virus craniotomies. The overlying cortical tissue was aspirated under irrigation with sterile 0.9% saline until the hippocampal capsule was exposed. A window implant consisting of a metal cannula (3 mm diameter, 1.7 mm height; McMaster), with a glass window (Warner) attached to its lower surface and 0.5 mm of shrink tubing around its upper rim, was inserted and cemented in place. A custom-made titanium head bar was secured to the skull using dental acrylic (Ortho-Jet, Lang Dental).

### Mass Spectrometry Data Acquisition

After 8 weeks of viral expression, mice were anesthetized with Tribromoethanol (800 mg/kg, i.p.) and transcardially perfused with ice-cold 1X PBS. MEC and CA1 were microdissected from the tissue, snap-frozen in liquid nitrogen, and stored at -80°C. Each tissue sample was transferred to a thick-walled 2 mL microcentrifuge tube and 250 μL of lysis buffer was added (20 mM HEPES, pH 7.4; 10 mM KCl, 0.05% w/v NP-40, 1X Roche protease/phosphatase inhibitors). A 5 mM steel bead (Qiagen) was then added to each sample tube, and samples were lysed in the Tissue Lyser II (Qiagen) for 2 minutes at 30 oscillations per second. All samples were then water bath sonicated at 37Hz for 5 minutes (30 seconds on/30 seconds off). Following the lysis steps, samples were centrifuged at 2000 x g for 15 minutes at 4 °C to clarify the lysate by removing heavy debris. Lysate supernatant was transferred to a new 1.5 mL microfuge tube, and the protein concentration was determined using a MicroBCA quantification assay according to the manufacturer’s protocol (Pierce).

Immunoprecipitation was performed using the Monoclonal anti-Flag M2 Antibody produced in mouse (F1804-200UG; Sigma) bound to M-280 Sheep Anti-Mouse IgG Dynabeads™ (11-202-D; Fisher Scientific) according to manufacturer protocols (5 μL of antibody per 5e107 beads for each sample). The antibodies were bound to the beads rotating end-over-end at 4 °C for 16 hours and washed 3 times in PBS containing 5 mg/mL bovine serum albumin on a magnet; following the last wash beads were brought up in 100 μL of Binding/Wash Buffer A (20 mM HEPES, pH 7.4; 10 mM KCl; 50 mM NaCl, 1 mM MgCl2; 0.05% w/v NP-40) for each sample. The bound beads were added to 250 μg of lysate diluted to 100 μL in Binding/Wash Buffer A (200 μL total). Additionally, both IgG control samples (beads with no anti-Flag antibody) and Mock control samples (beads with anti-Flag antibody but incubated with non-Flag lysates) were added to the study. The sample and antibody beads were then incubated at 37 °C for 30 minutes in a Thermomixer with agitation (700 rpm). Bound beads were then washed four times on a magnetic rack with 1 mL of Wash Buffer A, then two times with Wash Buffer B (20 mM HEPES, pH 7.4; 10 mM KCl; 0.05% w/v NP-40). At each wash, tubes were vortexed at max speed for 15 seconds. After the final wash, the supernatant was removed from the tubes in the magnetic rack, and 50 μL of 50 mM HEPES, pH 8, was added to each sample. Protein-bound bead samples were then reduced with 10 mM dithiothreitol for 30 minutes at 42 °C, alkylated with 15 mM iodoacetamide for 20 minutes at 25 °C in the dark, and digested with 500 ng of sequence-grade trypsin (Promega) at 37 °C for 20 hours. All on-bead digest steps were performed in a Thermomixer with agitation (700 rpm) to keep the beads suspended. Supernatant (peptide-containing) was removed from each digest on a magnetic rack and transferred to a new tube containing 1 μL of 10% TFA to quench the samples (pH was checked to ensure it was pH 3-4 or adjusted accordingly). Peptide samples were then purified using Millipore C18 zip-tips (Millipore, ZTC18S096) according to the manufacturer’s protocol and dried using a vacuum centrifuge.

A separate subset of peptides from the samples, following immunoprecipitation, also underwent a phospho-enrichment. Dried peptide samples from C18 zip-tip purification were resuspended in 50 μL of reconstitution solution (5% ACN, 50 mM ammonium bicarbonate) by pipetting at least 10 times, followed by vortexing. The samples were then treated with 5 µL of 5% TFA to mimic a secondary digest. From there, phospho-enrichment was completed per the PTMScan® IMAC Fe-NTA Magnetic Beads manufacturer’s protocol, with volume adjustments to match the starting sample volume while maintaining ratios. The PTMScan® IMAC Fe-NTA Magnetic beads were resuspended by rotating end-over-end on a rotator for 10 minutes at room temperature; 20 µL of 25% bead slurry (5 µL packed beads) was used per sample and transferred to a 2.0 mL microcentrifuge tube. The IMAC beads were washed three times using a magnetic cassette with 1 mL Wash Buffer (0.1% TFA, 80% acetonitrile). After the last bead wash, the reconstituted samples were transferred to the tube with the IMAC resin and mixed by pipetting, then incubated on a Thermomixer for 30 minutes at room temperature with agitation (700 rpm) to keep the beads suspended. After the incubation, the supernatant (phospho-depleted solution) was separated from the beads (bound phospho-peptides), and the beads were washed three times with 1 mL of Wash Buffer. Phospho-peptides were then eluted from the beads by adding 50 µL of Elution Buffer (50% acetonitrile, 2.5% ammonia) and incubated on the Thermomixer for 5 minutes at room temperature with agitation (700 rpm). The beads were allowed to settle on a magnetic rack, and the supernatant containing the eluted phospho-peptides was transferred to a clean 1.5 mL microcentrifuge tube. The elution process was repeated once more, and the supernatants were combined, and 40 µL of 20% TFA was added to acidify the eluate. The eluted phosphopeptides were dried in a vacuum centrifuge and reconstituted in 40 μL of 0.1% TFA and zip-tipped according to the manufacturer’s protocol (slight modification: use 40% acetonitrile with 0.1% TFA elution). The samples were then dried in a vacuum centrifuge, reconstituted in 20 μL of 0.1% TFA, and transferred to a mass spectrometry vial for analysis.

Dried peptide samples were reconstituted in 20 µL of 98% H2O/2% ACN with 0.1% formic acid by pipetting and vortexing. Samples were then analyzed using data-independent acquisition mass spectrometry (DIA-MS) on a Thermo Orbitrap Astral mass spectrometer coupled to the Vanquish Neo liquid chromatography system in the Mass Spectrometry and Protein Chemistry Service at The Jackson Laboratory as described previously^77^. An EASY-Spray column (PepMap Neo C18, 75 µm x 150 mm, #ES75150PN) was utilized for chromatographic separation of the peptides. Buffer A (100% H2O with 0.1% formic acid) and Buffer B (100% acetonitrile with 0.1% formic acid) were used for a 25-minute gradient ramping from 98%A/2%B to 10%A/90%B with a flow rate of 600 nL/min as described previously^77^. Detailed mass spectrometry instrument parameters can be found as described previously^77^.

### Anatomical reconstructions

Eight weeks after viral injections, mice were anesthetized with tribromethanol (800 mg/kg) and perfused with ice-cold 4% depolymerized paraformaldehyde in 0.1 M phosphate buffer (pH, 7.3). Brains were postfixed overnight at 4°C in the same fixative on a shaker table and were then transferred to 0.1 M phosphate buffer. Slices were made on a vibratome (60 µm-thick) and stored in 0.1 M phosphate buffer (pH 7.3) with 0.3% Sodium Azide at 4°C. Slices were mounted, coverslipped with Vectashield, and imaged on a Leica SP8 confocal microscope equipped with multiple laser lines, photomultipliers, and Lightning deconvolution. Both EGFP-labeled axons and tdTomato-labeled dendrites were captured with a 63x, 1.4 NA objective at a digital zoom yielding 50 nm x 50 nm x 100 nm voxels. After deconvolution, both axons and dendrites were analyzed with NeuronStudio. Reconstructions of the axonal segments were used to derive the mean diameter for each branch, and deviations greater than 1.5 SD were considered boutons, which we have found reliably predict synaptophysin-filled structures^78^. Dendrites were reconstructed and spines analyzed as published ^75^. To examine hTau spread into CA1, slices were stained with anti-FLAG (Rabbit anti-FLAG; Sigma). For the analysis of microglia, slices were stained with anti-IBA-1 (Rabbit anti-IBA1; Synaptic Systems) and anti-CLEC7A (rat anti-Dectin1; InvivoGen)^79^. For both sets of analyses, images were acquired with a 40x, 1.3 NA oil-immersion objective. All analyses were performed exactly as previously described^79^.

### Behavioral training and task on the linear track treadmill

The same behavioral setup was used for the imaging and behavioral experiments. The treadmill comprised a fabric belt (McMaster Carr) and a custom-built lick port that dispensed sucrose water, controlled by a solenoid valve (LHQA1231220H, The Lee Company). The belt was self-propelled, and its speed was tracked using an encoder (Broadcom) at the front wheel axle. An Arduino-based behavioral state machine (Bpod, Sanworks) and corresponding MATLAB GUI were used to control the reward valve and sensors and to track the encoder. Behavioral data, stimulations, and frame times were monitored and recorded using an NI DAQ-based acquisition system (National Instruments, PCIe-6341) and the MATLAB-based Wavesurfer software (version 0.982, Janelia). 5 to 7 days after surgery, the mice were placed on a water restriction protocol (1.5 mL per day). Three or four days into water restriction, animals were habituated to the experimenter for 5-6 days, followed by ∼3-5 days of head-fixed treadmill training. Training days were conducted during the animal’s dark cycle on a belt with no cues and with a sucrose reward (5-10% solution) dispensed at a random location each lap. During experimental days, mice learned to navigate a cue-rich belt (three cue sections: Velcro tape patches, thin hot glue sticks, and correction fluid dots) with a sucrose reward at a fixed location. Experimental sessions lasted 45-60 minutes, and animals were recorded at most once per day. Experimental sessions were performed 8 weeks after hTau injection.

The two cohorts differed in belt length and in reward contingency. For the imaging experiments, the belt was 180 cm long and sucrose reward was delivered at 40 cm regardless of licking (non-operant conditions). For the behavioral experiments, the belt was 200 cm long and reward delivery was contingent on licking within a 30-cm reward zone spanning positions 40-70 cm (operant conditions; one lick is sufficient to trigger reward delivery). For display and analysis, positions were circularly shifted so that the reward location is centered on the belt; positions in the figures are reported in these shifted coordinates.

For the imaging cohort, animals were additionally trained to remain stationary on a brake at the start of each session, which allowed the imaging field of view to be identified before the belt was released. A baseline imaging session was acquired on the last training day on the uncued belt and was used to identify the field of view for the subsequent experimental session. Imaging was active throughout all running, so the entire experience of each animal on the cue-rich belt was captured. All data reported here are from a single session per animal, corresponding to the first day on the cue-rich belt, except for the Ca^2+^ event amplitude analysis in **Fig. S4C-D**, which is from the baseline session on the uncued belt.

### In vivo two-photon Ca^2+^ imaging

All experiments were conducted in a dark box, and Ca^2+^ images were captured using a custom-built two-photon microscope (INSS, UK) with a Spectra-Physics Insight X3 laser. Images were collected with ScanImage R2021 software (Vidrio). Emission light passed through a T565lpxr dichroic mirror (Chroma) and an ET 510/80 nm (GCaMP6f channel, Chroma) bandpass filter, then was detected by a GaAsP photomultiplier tube (11706P-40, Hamamatsu). The images were recorded using ScanImage at 30 Hz and 512 x 512 pixels. Fields of view were 350 x 350 µm, and for animals with multiple recording days, we attempted to return to the same field of view. GCaMP6f-positive CA1 pyramidal cell somata and EGFP-positive MECIII axons were imaged through Nikon 16x, 0.8-numerical-aperture objectives and excited at 920 nm. To avoid photobleaching and signal instability, we minimized 920 nm laser power within each animal, typically 30-75 mW measured under the objective.

### Histology of mice following behavioral testing or Ca^2+^ imaging

Mice were transcardially perfused with phosphate-buffered saline (PBS), followed by 4% paraformaldehyde in PBS. Extracted brains were kept at 4°C overnight in 4% paraformaldehyde in PBS, then rinsed in cold PBS three times before storage at 4°C. Sagittal sections of paraformaldehyde-fixed brains were cut at 75 μm thickness and washed in cold PBS. All histological sections were mounted on glass slides using Fluromount mounting medium and imaged using a Leica MF175 wide-field microscope. Viral expression was verified histologically in every mouse included in this study. Mice were included only if EGFP was present in MEC layer III somata and in their axons in CA1 *stratum lacunosum-moleculare*; mice lacking detectable expression (n=5) in either compartment were excluded from all analyses.

### Data analysis

#### Analysis of LC-MS/MS data

All Orbitrap Astral RAW data files underwent automatic UniProtKB Mus musculus (sp_tr_incl_isoforms TaxID=10090; v2024-05-01) protein database searching using CHIMERYS with the Inferys 3.0 fragmentation prediction model through the Thermo Ardia Server and connected Proteome Discoverer workstation (Thermo). All unique sequences for the models in the study were also added to the protein databases to ensure all custom sequences were present. All other search parameters were set as described previously^77^, with the addition of a variable phosphorylation modification (+80-Da on Ser/Thr/Tyr amino acids). Sample data were normalized to total ion signal in the samples, and protein abundance-based ratio calculations were used for summed abundances, followed by a background-based t-test and Benjamini-Hochberg multiple-testing correction. Protein group master proteins determined by strict parsimony in Proteome Discoverer were utilized. The data were also run with and without imputation by low-abundance resampling for comparison. During the comparison, both the IgG and Mock controls were used to perform background subtractions for non-specific binding. Peptides were filtered using the following criteria: false discovery rate <= 0.05, coefficient of variation % <= 35%, and peptide spectral match >= 10. Keratins, known contaminants in mass spectrometry experiments, were excluded from the downstream analysis.

Analyses were carried out in R (v4.5.0) and RStudio (v2024.12.1) unless otherwise stated. To be classified as a binding partner of hTau, the log2 abundance ratio had to be significantly higher than that of the combined mock and IgG controls (p < 0.05). To be considered differentially bound by the mutant hTau protein compared to hTau^WT^, it was either 1) enriched in the mutant hTau interactome compared to control (p < 0.05) and enriched compared to hTau^WT^ (log2 abundance ratio >= 1, p < 0.05) or 2) enriched in the hTau^WT^ protein interactome (p < 0.05) but depleted in the mutant interactome compared to hTau^WT^ (log2 abundance ratio <= -1, p < 0.05). Identified hTau binding partners were compared to a benchmark dataset consisting of 14 previously published mass spectrometry datasets that identified tau binding partners using a variety of model organisms and methods. Proteins were classified as novel, known, or a close homolog of a known interactor (e.g., a different subunit). A network map illustrating the known protein-protein interactions between hTau binding partners was generated using the STRING database (v12.0) and Cytoscape (v3.10.4). The proteins largely belonged to 11 biological categories, and a subset of known and novel binding partners from each category was displayed. Volcano plots were created using ggplot2 (v4.0.3). P-values were transformed using -log10, and proteins were considered differentially bound if they met the significance criteria. The upset plot was created with the ComplexUpset package (v1.3.3). The heatmap was generated from proteins associated with the indicated GO terms, using normalized log2 abundance ratios and ComplexHeatmap (v2.26.1). For all over-representation analyses (ORA), the differentially bound proteins were separated into two groups: up (enriched in the interactome) or down (depleted in the interactome). The groups were run separately using functions from the clusterProfiler package^80^ (v4.16.0) with the mouse database org.Mm.eg.db (v3.21.0) using the default thresholds for compareCluster and enrichGO (adjusted p-value = 0.05, Benjamini-Hochberg for multiple testing corrections). Any protein bound by at least one hTau protein was included in the background gene set and used in the analysis. The ‘simplify’ function was used to decrease term redundancy for visualization purposes. GO terms not applicable to brain tissue were excluded, and some of the remaining top GO terms included in the graphs were shortened or abbreviated for visual purposes. The full, unfiltered ORA output as well as final filtered GO terms are included as supplementary tables. Dot plots were created using ggplot2 (v4.0.3).

#### Ca^2+^ signal extraction and activity map generation

To extract Ca^2+^ signals from the population of CA1 pyramidal neurons, motion correction was performed using Suite2p^81^ (version 0.14.4), and ROIs were identified by applying a custom-pretrained Cellpose^82^ (version 2.3.2) model in Suite2p. We initially included all ROIs within the recorded fields of view, then manually curated them by excluding ROIs that did not correspond to somas but were misidentified by automatic ROI generation. We visually inspected recordings for z-drift during Suite2p processing and excluded all datasets in which motion correction was unsuccessful. We performed further analyses using custom MATLAB code (versions 2024b or 2026a). First, raw fluorescence signals were converted to Δf/f, calculated as (f - f_0_)/f_0_. f_0_ was defined as the mode of the fluorescence histogram. The Δf/f calculation was followed by neuropil correction (subtraction of 70% of the neuropil Δf/f signal obtained via Suite2p). Significant Ca^2+^ events were identified as transients exceeding three times the standard deviation of the baseline noise. For all recordings, spatial maps were next generated by dividing the 180-cm belt (one lap) into 50 spatial bins (3.6 cm each) and taking the mean of Δf/f values from periods of running (when the animal’s speed exceeded 2.5 cm/s) within each spatial bin for every lap. For pyramidal neuron recordings, where cellular density can cause cross-contamination, these spatially binned activity maps were used to calculate noise correlations between neighboring ROIs (within three soma diameters). In this noise correlation, Pearson’s correlation coefficient thresholds of 0.35-0.4 were applied to identify potential signal cross-contamination, and contaminated ROIs were excluded from further analysis. The spatial bounds of the “reward zone” (± 18 cm around the reward location) and “away zone” (matching the size of the reward zone and shifted by 90 cm, equivalent to half the belt length) were defined during post hoc analysis to best characterize the reward overrepresentation and putative BTSP events relative to the reward. For visualization, spatial maps were smoothed using a three-point boxcar filter and centered such that the reward location corresponded to spatial bin 26.

#### CA1 place cell identification

Place cells were determined as previously described^48,83^. In brief, from each CA1 pyramidal neuron’s spatial map of mean Δf/f, we first identified potential onset laps for a place field (induction lap). Place fields were defined as those spatial bins with contiguous activity >20% of the peak mean Δf/f. Place field appearance or induction occurred at a lap where significant Ca^2+^ activity was within the neuron’s eventual place field, and two out of the following five laps also had significant activity in the eventual place field. If multiple laps met these criteria per neuron, the first instance was used as the induction, unless the place field generated was weak and disappeared for more than 20 laps at some point. Only the laps following place field induction were used to determine place cell identity. CA1 place cells were defined as neurons exhibiting (1) significant spatial information about the linear track position (outside the 95% confidence interval of values obtained from shuffled data) and (2) high place field reliability, defined as significant activity on more than 33% of laps following place field induction. Spatial information was calculated as described previously^83^ and compared to 100 shuffles of the activity. For shuffling, Δf/f from periods when the mouse’s velocity exceeded 2.5 cm/s was circularly rotated by 500 frames and divided evenly into six sections, which were permuted in pseudo-random order.

##### Population vector correlations

Population vector (PV) analyses were restricted to identified place cells and to the first 100 laps; mice that did not complete 100 laps were excluded. For each cell and lap, the spatial activity profile (50 bins) was z-scored across bins; bins without data and laps with flat profiles contributed zero. The PV for each lap was the concatenation of these z-scored profiles across cells. To prevent differences in cell number from influencing the correlations, place cells were randomly subsampled in every mouse, repeated over 20 independent draws. For each draw, Pearson correlations were computed between the PVs of all lap pairs, yielding a 100 × 100 matrix; correlation values along the diagonal were excluded. Because neurons share spatial activity structure, PVs remain correlated even when cell identity is scrambled. To isolate the component of lap-to-lap similarity attributable to individual place cells maintaining their fields, the matrix was recomputed after permuting cell identities independently on each lap, 50 times per draw, and the mean shuffled matrix was subtracted from the observed matrix. Corrected matrices were averaged across draws within each mouse and then across mice within each group (**Fig. 3J**). For quantification, the 100 laps were divided into five 20-lap sections, and the mean corrected correlation across all unique lap pairs within a section was computed per mouse, requiring at least 20 valid lap pairs per section (**Fig. 3K**).

##### Place field amplitude

For each place cell, the spatial activity profile was averaged across laps following place field induction, either across all laps or across only those laps containing significant Ca^2+^ activity within the place field (“active laps”). Place field amplitude was then defined as the maximum of this lap-averaged profile, yielding a single value per cell (Fig. 4D; Fig. S3).

##### Lap-by-lap center of mass and spatial variability

For each place cell and each lap following place field appearance, the center of mass (COM) of the Δf/f spatial profile was computed and expressed as its distance from the place field peak (**Fig. 4F-G**). Because the belt is circular, all distances and averages were computed using circular statistics. Spatial variability was quantified per mouse as the circular median absolute deviation (MAD) of these lap-by-lap COM positions (**Fig. 4H**). The same measure was applied to the positions of putative BTSP events to quantify their spatial variability (**Fig. 4Q**, see paragraph on “*Putative BTSP event detection”*).

#### Putative BTSP event detection

Putative BTSP event detection was performed across all spatial locations. Only cells with more than 20 significant Ca^2+^ events (amplitude greater than three times the standard deviation of baseline noise) during running and whose top 10% event amplitude threshold exceeded 1Δf/f were included in this analysis (these were considered “active neurons”). Putative BTSP events were identified using criteria adapted from previous whole-cell^20,51^ and GCaMP6f imaging studies^22,52–59^. These were events that (1) were large Ca^2+^ transients, reaching amplitudes within the top 10% of all significant events for each neuron, and >1 Δf/f; (2) were followed by significant activity within 45 cm of the event peak in at least three of the subsequent five laps; (3) were followed by backward-shifted activity, with the peak of that activity’s mean Δf/f spatial profile across those five laps occurring at or behind the position of the event peak. Events meeting criterion (1) are referred to as BTSP candidate events. All events fitting criteria (1) - (3) were included for further analysis. Spatial maps of putative BTSP events were generated for each cell, in which each spatial bin was scored as having a putative BTSP onset (1) or not (0). The putative BTSP event onset was the time at which the event exceeded the significance threshold of three standard deviations above the noise band. To test whether the results depended on the exact amplitude criterion, we repeated the following analyses with the top 10% threshold in criterion (1) replaced by the top 5% or the top 15% of significant event amplitudes per cell: peri-event Δf/f, spatial distribution of putative BTSP events, and event probability in each zone (**Fig. S7**).

#### Behavioral data quantification

Behavioral measures were quantified separately for the two cohorts, which differed in belt length, spatial binning, reward contingency, and the behavioral states included in the analysis.

##### Imaging cohort

As for the Ca^2+^ signal analysis, spatial maps of licking and running were constructed by dividing the belt (180 cm per lap) into 50 spatial bins (3.6 cm each). Only periods in which the animal ran faster than 2.5 cm/s were included. Across all laps, lick rate and velocity were averaged within each spatial bin. For statistical analysis, the 50-bin spatial maps were averaged into 10 bins and analyzed with a two-way mixed ANOVA (group × position). p-values for the group and group × position effects were obtained by permuting group labels across mice (5000 permutations); the p-value for position was Greenhouse–Geisser corrected. In this cohort, reward was delivered non-operantly at a fixed location.

##### Behavioral cohort

The belt (200 cm per lap) was divided into 100 spatial bins (2 cm each), and both running and standing periods were included. In this cohort, reward delivery was operant and required licking within the reward zone for the reward to be delivered. *Lick selectivity index.* On each lap, the lick rate was calculated as the number of licks divided by the time spent within a zone. The lick selectivity index (LSI) was calculated as (R_pre − R_away)/(R_pre + R_away), where R_pre and R_away are the lick rates within the 18-cm zone immediately preceding the reward location and within an equally sized zone ending 100 cm past the reward location, respectively. Positive values indicate preferential licking before reward. Laps in which neither zone contained licks were assigned an LSI of 0. *Anticipatory slowing.* Anticipatory slowing was calculated per lap as (V_away − V_pre)/V_away, where V_pre and V_away are the mean velocities within the same 18-cm pre-reward and away zones, and is expressed as a percentage.

##### Lap of LSI threshold crossing

To quantify when spatially selective licking emerged, the lap-by-lap LSI was smoothed with a trailing 5-lap moving average. Crossings were defined as laps in which the smoothed LSI exceeded 0.5 after being at or below 0.5 on the preceding lap. We used the last such crossing, as it marks the lap beyond which lick selectivity remained stably above threshold, rather than the first, potentially transient, crossing. For both measures in the behavioral cohort, per-lap values were averaged within successive sections of 40 laps and analyzed with linear mixed-effects models (group × section, mouse as a random intercept).

#### Statistical methods

The exact sample size (n) for each experimental group is indicated in the figure legend. No statistical methods were used to predetermine sample sizes, but our sample sizes are similar to those reported in previous publications. Experiments and data analyses were not randomized and not performed blind to the experimental conditions. If not otherwise indicated in the figure, data are shown as mean ± SEM. All tests were two-tailed, with α = 0.05. Imaging and behavioral analyses were performed in MATLAB (MathWorks, R2024b and R2026a), anatomical analyses in GraphPad Prism, and proteomic analyses in R (v4.5.0).

Data distributions were tested for normality using the Lilliefors test for imaging and behavioral measures, and the D’Agostino-Pearson omnibus test for anatomical measures; for mixed models and ANOVAs, we instead assessed robustness by examining Q-Q plots of the residuals. Two-group comparisons of per-animal values were performed using Welch’s t-test (not assuming equal variances) when both groups were consistent with normality and using the Mann-Whitney U test otherwise. Distributions of individual structural measurements, i.e., bouton sizes, spine head volumes, spine neck lengths, and nearest-neighbor distances, were compared between groups using the two-sample Kolmogorov-Smirnov test. Effect sizes are reported as the difference between group means with its 95% confidence interval and Hedges’ g for Welch’s t-tests, and as the difference between medians with the rank-biserial correlation for Mann-Whitney tests.

Spatial profiles of behavior were analyzed with two-way mixed ANOVAs (group × position) with Greenhouse-Geisser-corrected degrees of freedom; because residuals were not normally distributed for all measures, p-values for the group and group × position effects were obtained by permuting group labels across animals (5000 permutations). Activity around putative BTSP events was analyzed with two-way repeated-measures ANOVAs (group × lap) with Greenhouse–Geisser correction. Measures with repeated observations per animal, or with missing values in individual animals, were analyzed with linear mixed-effects models including animal as a random intercept, fitted by restricted maximum likelihood with effects coding, and tested using F-tests with Satterthwaite degrees of freedom. Cell-level place field amplitudes were log-transformed before analysis because residuals were right-skewed on the raw scale. We compared distributions of per-animal measures using exact permutation tests of group labels, with the total variation distance between the group-averaged distributions as the test statistic. Detailed statistics for each panel, including tests, test statistics, degrees of freedom, exact p-values, and effect sizes, are provided in **Table S3**.

## Data Availability

The data that support the findings of this study are available from the corresponding author upon request. The mass spectrometry proteomics data will be deposited in the PRIDE repository.

## Code Availability

The code that supports the findings of this study is available from the corresponding author upon request.

## Reagent Availability

The plasmids that were used to make the hTau AAVs will be deposited at Addgene.

