## Supplemental Figures and Table S3 for "Entorhinal mutant tau expression disrupts synaptic connectivity and plasticity-dependent hippocampal spatial coding"

#### Figures S1-7

#### Table S3

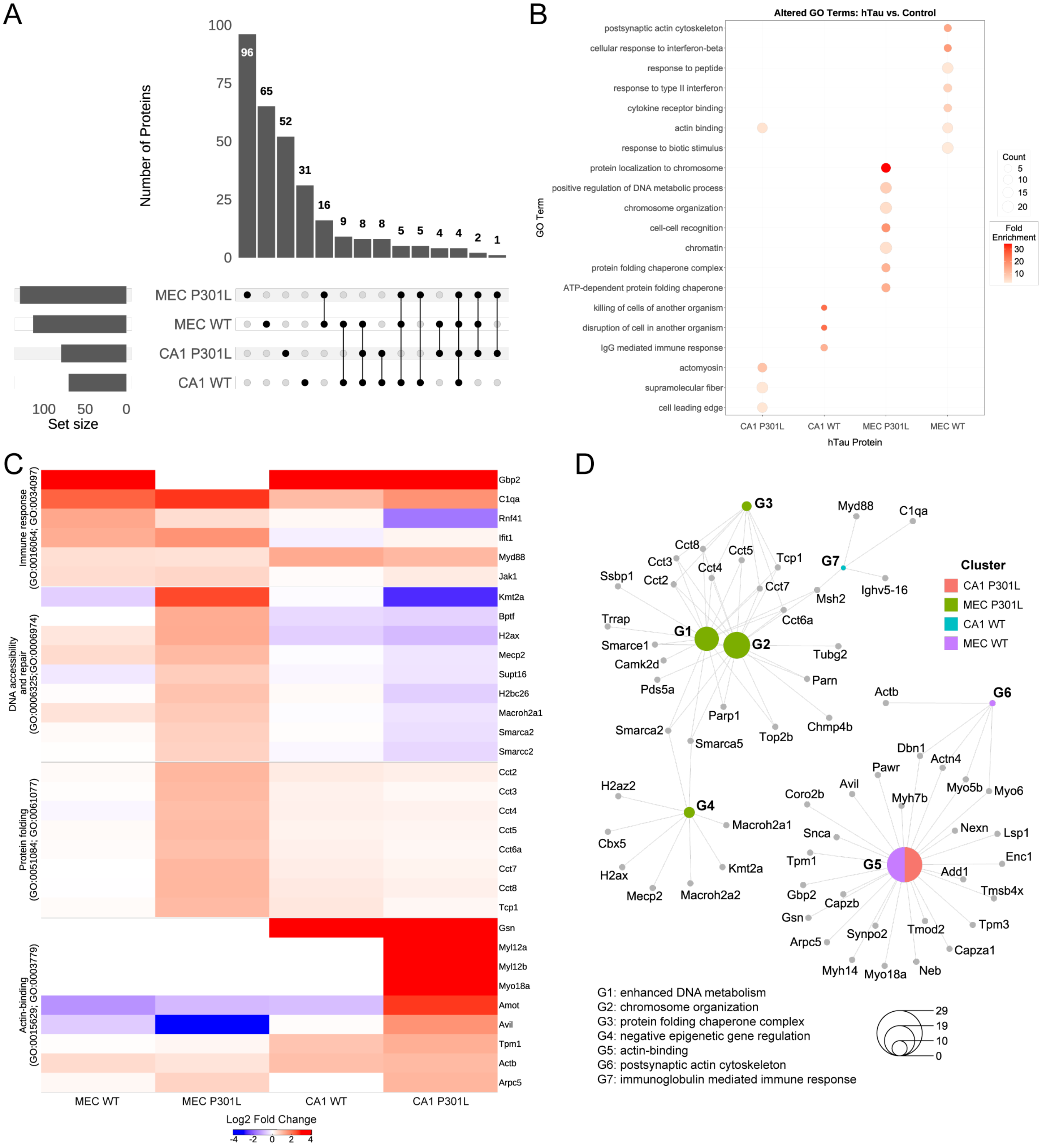

**Figure S1: Proteomic analyses of hTau binding partners in MECIII soma/dendrites and in MECIII axons in CA1.** (A) An upset plot of hTau-binding proteins found across the different sample types. (B) Enriched GO terms for CA1 and MECIII hTau binding partners vs. control samples (mock transduction and IgG-only controls from B6 mice). (C) Hierarchical clustering of the samples based on select protein abundances compared to control samples. The proteins were enriched for in the depicted GO terms. The color scale indicates the level of relative protein abundance from enriched (red) to depleted (blue). (D) Gene-concept network constructed from the over-representation analysis comparing the interactomes of either $hTau^{WT}$ or $hTau^{P301L}$ to control. The proteins associated with the top GO terms (G1-G7) are depicted.

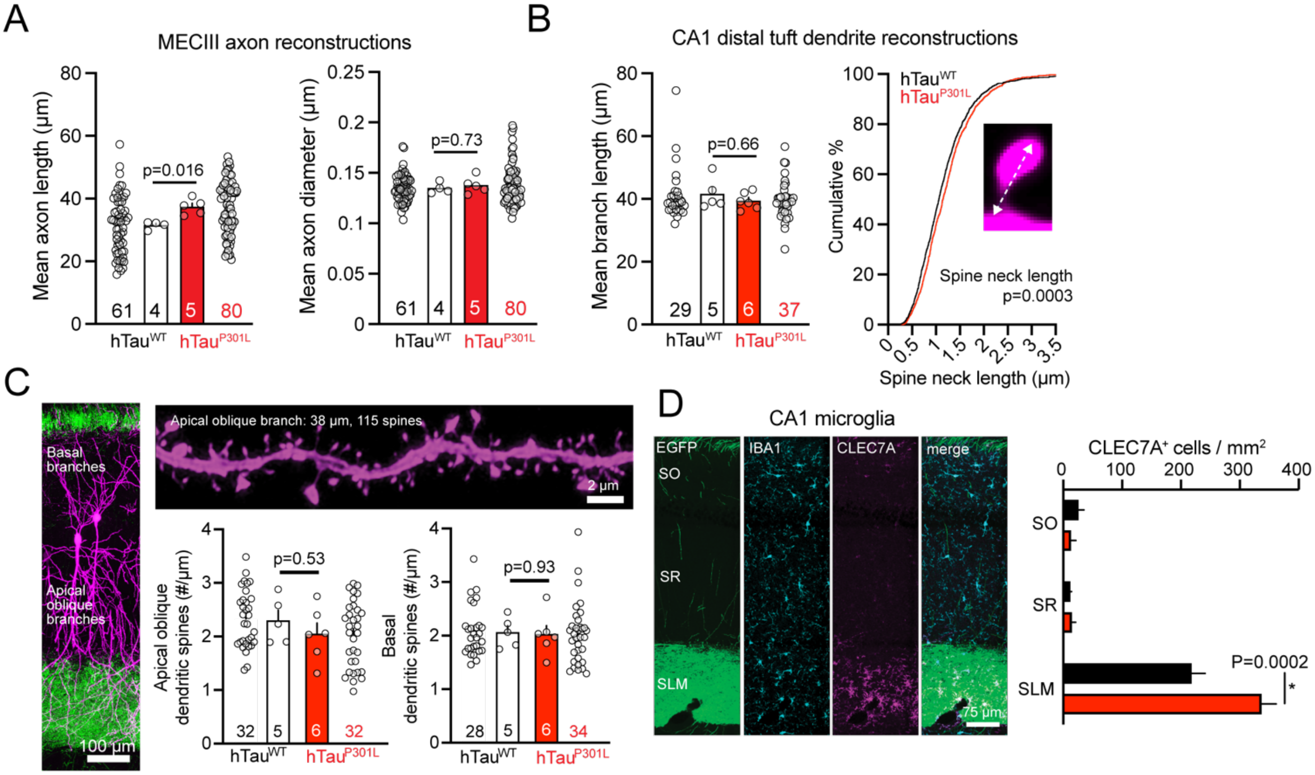

**Figure S2: Additional data for the reconstruction of MECIII axons and CA1 dendrites.** (A) Axonal reconstruction lengths (left; n=9 mice, Mann-Whitney U Test, $P=0.016$) and mean axon diameters (right; n=9 mice, Mann-Whitney U Test, $p=0.73$) from the data used in Figure 1. (B) Dendritic reconstruction lengths (left; n=11 mice, Mann-Whitney U Test, $p=0.66$) and dendritic spine neck lengths (two-tailed KS test, $p=0.0003$) from the distal tuft dendrites. (C) Apical oblique dendritic spine densities (left; n=11 mice, Mann-Whitney U Test, $p=0.537$) and basal dendritic spine densities (right; n=11 mice, Mann-Whitney U Test, $p=0.931$). (D) The density of CLEC7A microglia is increased in the SLM and higher with $hTau^{P301L}$ than with $hTau^{WT}$ (two-way ANOVA; main effect of region: $F(2,15)=192.2$; main effect of virus: $F(1,15)=8.473$; region/virus interaction: $F(2,15)=10.94$; Holm-Sidak’s post hoc test, $p=0.0002$). For detailed statistical information, see **Table S3.**

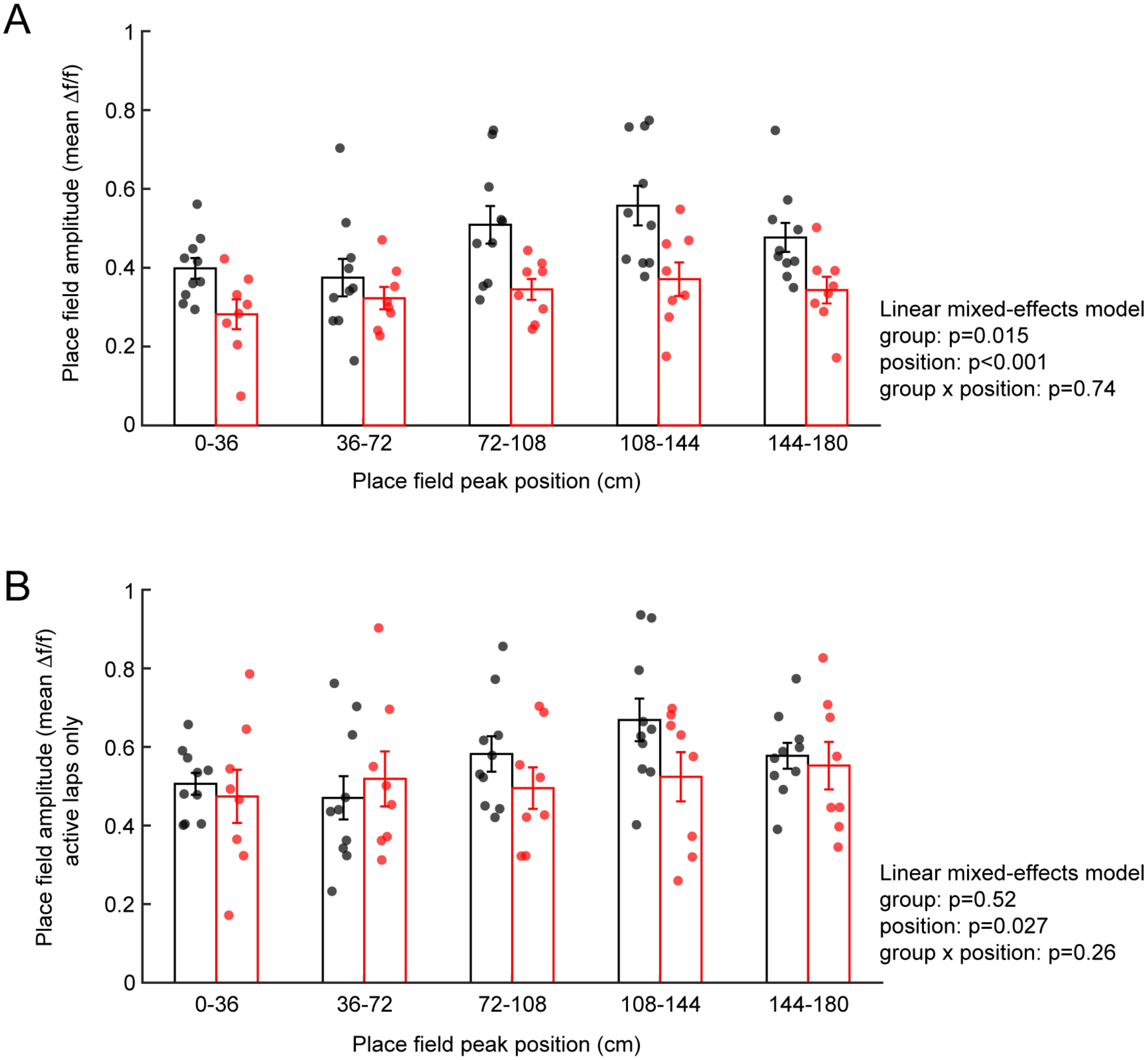

**Figure S3: The reduction in place field amplitude in $hTau^{P301L}$ mice reflects fewer active laps across the belt.** (A) Place field amplitude (peak of the lap-averaged $\Delta f/f$ profile across all laps) as a function of place field peak position (36-cm bins) in $hTau^{WT}$ (black, n = 10 mice) and $hTau^{P301L}$ (red, n = 8 mice) mice. (B) Same as (A), but PF amplitude was calculated only across laps with significant $Ca^{2+}$ activity (“active laps”). Bars show mean ± SEM across mice; points represent individual mice. Linear mixed-effects models on log-transformed PF amplitude (see **Table S3**).

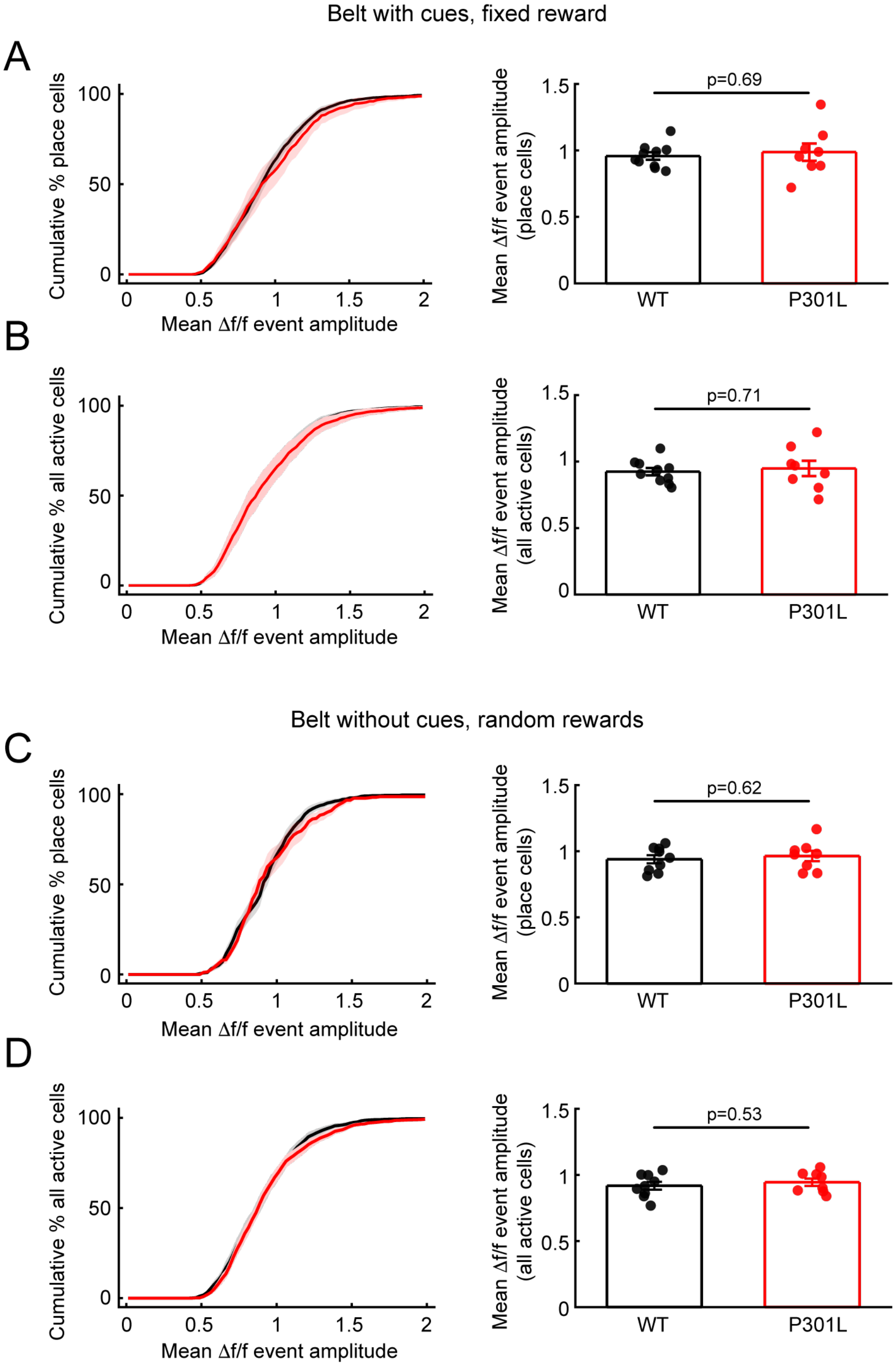

**Figure S4: $Ca^{2+}$ event amplitudes are similar in $hTau^{WT}$ and $hTau^{P301L}$ mice across environments and functional cell populations.** (A-B) Belt with cues and fixed reward ($hTau^{WT}$, $n = 10$ mice; $hTau^{P301L}$, $n = 8$ mice). Left, cumulative distribution of mean $Ca^{2+}$ event amplitude ($\Delta f/f$) per cell for place cells (A) and all active cells (B). Right, mean event amplitude per mouse. Welch's t-tests: (A) $p = 0.69$, (B) $p = 0.71$. (C-D) Same as (A-B), for the baseline session on a belt without cues with randomly delivered rewards ($hTau^{WT}$, $n = 9$ mice; $hTau^{P301L}$, $n = 8$ mice); Welch's t-tests, (C) $p = 0.62$, (D) $p = 0.53$. Only significant $Ca^{2+}$ events (amplitude exceeding 3 times the standard deviation of the baseline noise) were included. Active cells and place cells were defined as described in the **Methods**. $hTau^{WT}$, black; $hTau^{P301L}$, red. Cumulative distributions and bars show mean ± SEM across mice; points represent individual mice. For detailed statistical information, see **Table S3**.

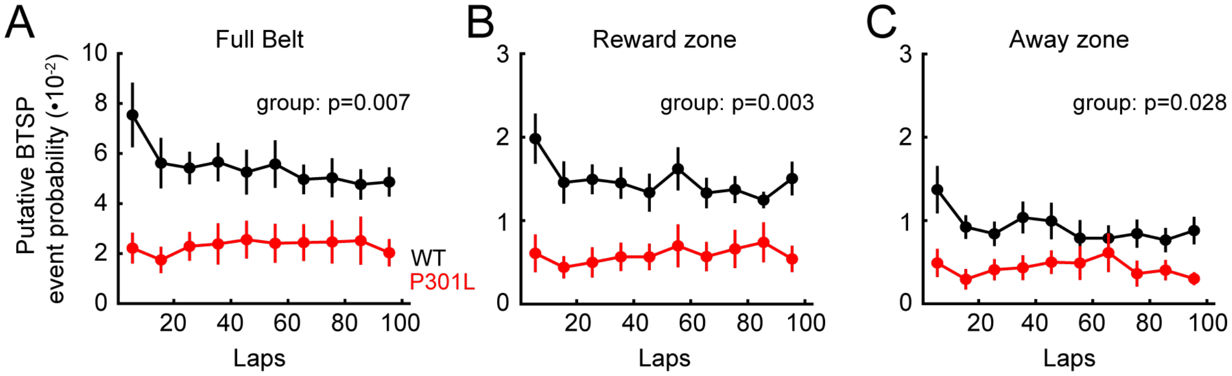

**Figure S5: Putative BTSP event probability declines with experience**. Probability of putative BTSP events across the first 100 laps (sections of 10 laps) for the full belt (A), the RZ (±18 cm around the reward) (B), and an equally sized away zone (AZ) located 90 cm from the RZ (C). $hTau^{WT}$, black ($n = 10$ mice); $hTau^{P301L}$, red ($n = 8$ mice). Mean ± SEM across mice. Linear mixed-effects models (group × section, mouse as random intercept); group p-values are shown in the panels. Laps 91-100 vs. 1-10 (Holm-corrected): (A) $hTau^{WT}$ $p = 1.7×10^{-7}$, $hTau^{P301L}$ $p = 0.51$; (B) $hTau^{WT}$ $p = 0.0030$, $hTau^{P301L}$ $p = 0.36$; (C) $hTau^{WT}$ $p = 2.7×10^{-4}$, $hTau^{P301L}$ $p = 0.20$. For detailed statistical information, see **Table S3**.

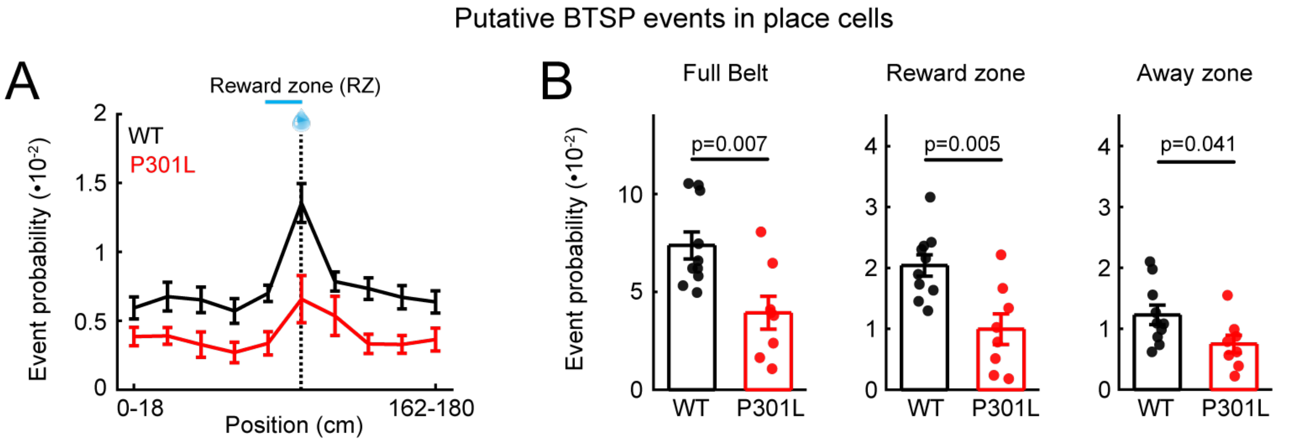

**Figure S6: Putative BTSP events are reduced in place cells in $hTau^{P301L}$ mice.** (A) Probability of putative BTSP events in place cells as a function of position along the belt (18-cm bins). Blue bar, reward zone (RZ, ±18 cm around the reward). (B) Probability of putative BTSP events in place cells across the full belt (left), in the RZ (middle), and in an equally sized away zone (AZ) located 90 cm from the RZ (right). Welch's t-tests: full belt, $p = 0.0066$; RZ, $p = 0.0047$; AZ, $p = 0.041$. $hTau^{WT}$, black ($n = 10$ mice); $^{hTauP301L}$, red ($n = 8$ mice). Mean ± SEM across mice; points represent individual mice. For detailed statistical information, see **Table S3**.

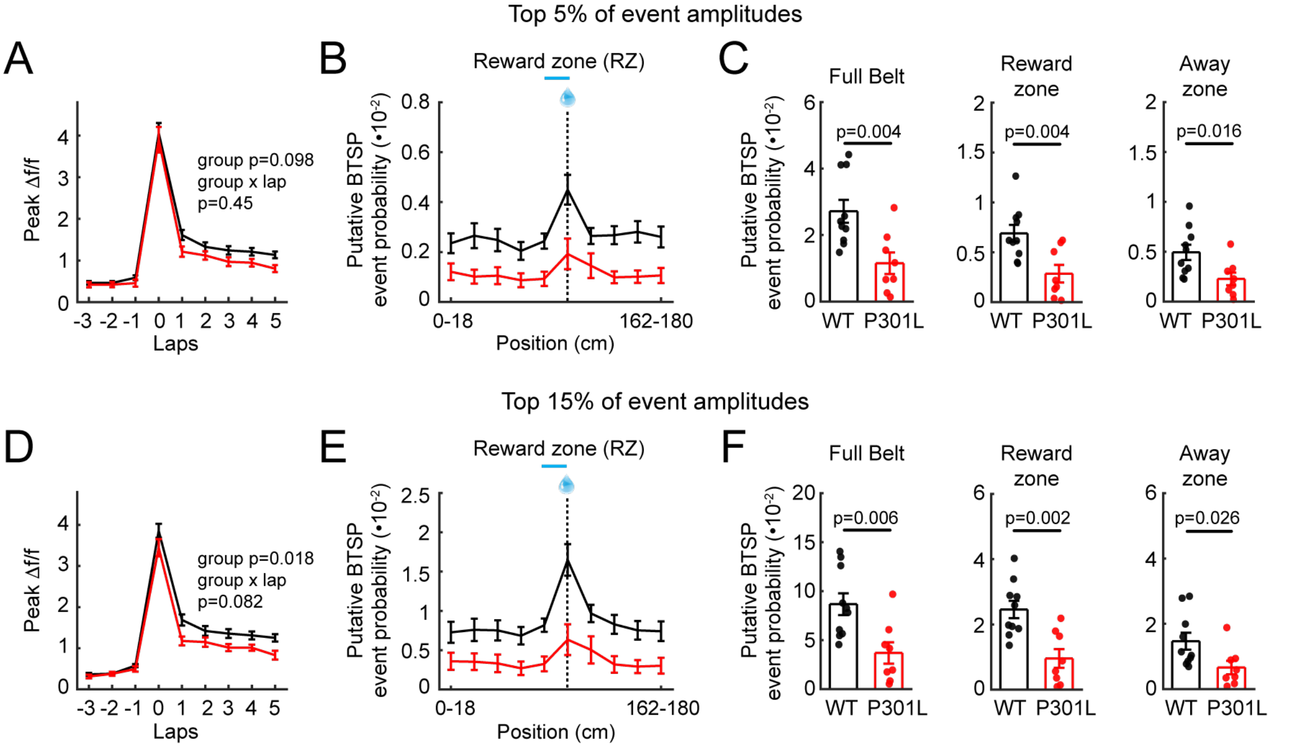

**Figure S7: Reduced putative BTSP event probability in $hTau^{P301L}$ mice is robust to the candidate event threshold**. (A-C) Same analyses as in **Fig. 4J-L**, with candidate events defined as the top 5% (instead of 10%) of each cell's event amplitudes. (A) Peak $\Delta f/f$ on laps relative to the putative BTSP event (lap 0). Two-way repeated-measures ANOVA (group × lap, Greenhouse-Geisser corrected): group $p = 0.098$, group × lap $p = 0.45$. (B) Probability of putative BTSP events as a function of position along the belt (18-cm bins). Blue bar, reward zone (RZ, ±18 cm around the reward). (C) Probability of putative BTSP events across the full belt (left), in the RZ (middle), and in an equally sized away zone (AZ) located 90 cm from the RZ (right). Welch's t-tests: full belt, $p = 0.0044$; RZ, $p = 0.0045$; AZ, $p = 0.016$. (D-F) Same as (A-C), with candidate events defined as the top 15% of each cell's event amplitudes. (D) Group $p = 0.018$, group × lap $p = 0.082$. (F) Full belt, $p = 0.0058$; RZ, $p = 0.0016$; AZ, $p = 0.026$. The same active cells as in **Fig. 4** were analyzed. $hTau^{WT}$, black ($n = 10$ mice); $hTau^{P301L}$, red ($n = 8$ mice). Mean ± SEM across mice; points represent individual mice. For detailed statistical information, see **Table S3**.

### Table S3: Statistical Summary

| Figure panel | Measure | Comparison | n mice | Normal. test | Test | Statistic (df) | P | Effect size [95% CI]) | Post hoc (correction) |
|---|---|---|---|---|---|---|---|---|---|
| **1D** | Enriched GO terms: CA1 P301L vs Control | CA1 P301L vs Control | 5 P301L/ 13 control (4 CA1 IgG, 4 S1 IgG, 5 S1 mock) | not assumed | Hypergeometric test | n/a | p.adjust < 0.05 = 20 terms | Fold Enrichment: 2.98 to 15.15 | n/a |
| **1D** | Enriched GO terms: MEC P301L vs Control | MEC P301L vs Control | 5 P301L/ 13 control (4 EC IgG, 4 S1 IgG, 5 S1 mock) | not assumed | Hypergeometric test | n/a | p.adjust < 0.05 = 114 terms | Fold Enrichment: 1.81 to 34.36 | n/a |
| **1D** | Enriched GO terms: CA1 WT vs Control | CA1 WT vs Control | 6 WT/ 14 control (4 CA1 IgG, 4 S1 IgG, 6 S1 mock) | not assumed | Hypergeometric test | n/a | p.adjust < 0.05 = 6 terms | Fold Enrichment: 13.03 to 24.42 | n/a |
| **1D** | Enriched GO terms: MEC WT vs Control | MEC WT vs Control | 6 WT/ 14 control (4 EC IgG, 4 S1 IgG, 6 S1 mock) | not assumed | Hypergeometric test | n/a | p.adjust < 0.05 = 14 terms | Fold Enrichment: 2.24 to 16.96 | n/a |
| **1D** | Enriched GO terms: CA1 P301L vs WT | P301L vs. WT | 5 P301L/ 6 WT | not assumed | Hypergeometric test | n/a | p.adjust < 0.05 = 3 terms | Fold Enrichment: 3.77 to 12.45 | n/a |
| **1D** | Enriched GO terms: MEC P301L vs WT | P301L vs. WT | 5 P301L/ 6 WT | not assumed | Hypergeometric test | n/a | p.adjust < 0.05 = 15 terms | Fold Enrichment: 4.54 to 34.11 | n/a |
| **1I** | Axonal Bouton Density | WT vs. P301L | 4 WT/5 P301L mice | not assumed | Mann-Whitney U-test | U=9 | 0.9048 | | n/a |
| **1J** | Axonal Bouton sizes | WT vs. P301L | max. diameter, n=295 WT and n=496 P301L | D’Agostino and Pearson; P<0.0001 for both | Two-tailed Kolmogorov-Smirnov test | Kolmogorov-Smirnov D=0.098 | 0.1223 | | n/a |
| **1L** | Dendritic Spine Density: Tuft branches | WT vs. P301L | 5 WT/6 P301L mice | not assumed | Mann-Whitney U-test | U=2 | 0.0173 | | n/a |
| **1M** | Dendritic spine head volume: Tuft synapses | WT vs. P301L | Spine head volume, n=1496 WT and n=1277 P301L | D’Agostino and Pearson; P<0.0001 for both | Two-tailed Kolmogorov-Smirnov test | Kolmogorov-Smirnov D=0.06563 | 0.0053 | | n/a |

| | | | | | | | | | |
|---|---|---|---|---|---|---|---|---|---|
| **1N left** | Nearest neighbor distances: $1^{st}$ quartile Tuft synapses | WT vs. P301L | distances, n=384 WT and n=288 P301L | D’Agostino and Pearson; P<0.0001 for both | Two-tailed Kolmogorov-Smirnov test | Kolmogorov-Smirnov D=0.1476 | 0.0015 | | |
| **1N right** | Nearest neighbor distances: 4th quartile Tuft synapses | WT vs. P301L | distances, n=323 WT and n=350 P301L | D’Agostino and Pearson; P<0.0001 for both | Two-tailed Kolmogorov-Smirnov test | Kolmogorov-Smirnov D=0.04515 | 0.8833 | | |
| **2E** | Velocity (cm/s) | Group × position (10 bins) | 14 WT/19 P301L mice | not assumed | Two-way mixed ANOVA, permutation P (5000 perm.); GG-corrected df | Group: F(1, 31) = 3.58<br>Position: F(2.19, 68.04) = 54.44<br>Interaction: F(2.19, 68.04) = 0.37 | 0.069<br><br>$1.5 \times 10^{-15}$<br><br>0.76 | 4.32 [−0.002, 8.64] | n/a |
| **2E** | lick rate (Hz) | Group × position (10 bins) | 14 WT/19 P301L mice | not assumed | Two-way mixed ANOVA, permutation P (5000 perm.); GG-corrected df | Group: F(1, 31) = 18.82<br>Position: F(1.84, 56.98) = 57.62<br>Interaction: F(1.84, 56.98) = 1.63 | $4 \times 10^{-4}$<br><br>$7.5 \times 10^{-14}$<br><br>0.19 | 0.83 [0.45, 1.20] | n/a |
| **2F top** | Anticipatory slowing (%) | Group × section (5 × 40 laps) | 14 WT / 19 P301L mice; per section WT 14/14/14/11/5, P301L 19/19/18/17/14 | Q–Q plots inspected | LME: slowing ~ group × section + (1\|mouse); | Group: F(1, 31.31) = 2.39<br>Section: F(4, 104.33) = 23.25<br>Interaction: F(4, 104.33) = 4.84 | 0.13<br><br>$9.3 \times 10^{-14}$<br><br>0.0013 | n/a | FDR<br><br>S1: 3.3 [−9.2, 15.9], 0.60<br>S2: −6.8 [−19.3, 5.8], 0.47<br>S3: −5.6 [−18.2, 7.0], 0.47<br>S4: −12.7 [−25.6, 0.3], 0.14<br>S5: −21.3 [−36.0, −6.5], 0.026 |
| **2F bottom** | Lick selectivity index | Group × section (5 × 40 laps) | 14 WT / 19 P301L mice; per section WT 14/14/14/11/5, P301L 19/19/18/17/14 | Q–Q plots inspected | LME: LSI ~ group × section + (1\|mouse); | Group: F(1, 33.68) = 13.70<br>Section: F(4, 106.85) = 91.98<br>Interaction: F(4, 106.85) = 2.75 | $7.6 \times 10^{-4}$<br><br>$1.1 \times 10^{-33}$<br><br>0.032 | n/a | FDR<br><br>S1: −0.05 [−0.17, 0.08], 0.49<br>S2: −0.17 [−0.29, −0.04], 0.022<br>S3: −0.23 [−0.36, −0.10], 0.0022<br>S4: −0.17 [−0.31, −0.03], 0.022<br>S5: −0.31 [−0.49, −0.14], 0.0022 |
| **2G** | Last lap crossing LSI = 0.5 | WT vs. P301L | 14 WT / 19 P301L mice | Lilliefors normal<br><br>WT p = 0.098; | Welch's t-test, two-tailed | t(28.56) = 3.11 | 0.0043 | 48.7 [16.6, 80.9];<br><br>Hedges' g = 1.07 | n/a |

| | | | | | | | | | |
|---|---|---|---|---|---|---|---|---|---|
| | | | | P301L p = 0.19) | | | | | |
| **2H** | Successful laps (%) | WT vs. P301L | 14 WT / 19 P301L mice | Lilliefors: WT normal (p = 0.14);<br><br>P301L non-normal (p ≤ 0.001) | Mann–Whitney U test, two-tailed | U = 102.0 | 0.27 | 1.8<br><br>rank-biserial r = 0.23 | n/a |
| **3D** | Velocity (cm/s) | Group × position (10 bins) | 10 WT / 8 P301L mice | not assumed | Two-way mixed ANOVA, permutation p (5000 perm.); GG-corrected df | Group: F(1, 16) = 1.47<br>Position: F(2.03, 32.41) = 31.39<br>Interaction: F(2.03, 32.41) = 0.90 | 0.24<br><br>$2.4 \times 10^{-8}$<br><br>0.42 | 3.82 [−3.01, 10.64] | n/a |
| **3D** | Lick rate (Hz) | Group × position (10 bins) | 10 WT / 8 P301L mice | not assumed | Two-way mixed ANOVA, permutation p (5000 perm.); GG-corrected df | Group: F(1, 16) = 3.75<br>Position: F(1.43, 22.94) = 28.24<br>Interaction: F(1.43, 22.94) = 1.06 | 0.066<br><br>$3.8 \times 10^{-6}$<br><br>0.35 | 0.34 [−0.08, 0.76] | n/a |
| **3F** | Place cell fraction (% CA1 cells) | WT vs. P301L | 10 WT / 8 P301L mice | Lilliefors: normal (WT p = 0.29; P301L p = 0.10) | Welch's t-test, two-tailed | t(15.27) = −3.81 | 0.0017 | −12.0 [−18.7, −5.3];<br><br>Hedges' g = −1.72 | n/a |
| **3G** | Spatial information (SI, per-mouse mean) | WT vs. P301L | 10 WT / 8 P301L mice | Lilliefors: normal (WT p = 0.27; P301L p ≥ 0.5) | Welch's t-test, two-tailed | t(12.53) = −3.03 | 0.010 | −0.025 [−0.043, −0.007];<br><br>Hedges' g = −1.26 | |
| **3H** | Place field peaks (% of CA1 cells per bin) | Group × position (10 bins, 18 cm) | 10 WT / 8 P301L mice | Q-Q plots inspected | LME: fraction ~ group × position + (1\|mouse); | Group: F(1, 16) = 14.42<br>Position: F(9, 144) = 18.98<br>Interaction: F(9, 144) = 4.35 | 0.0016<br><br>$1.3 \times 10^{-20}$<br><br>$5.0 \times 10^{-5}$ | n/a | FDR<br><br>90-108 cm: −4.02 [−5.18, −2.85], $4.4 \times 10^{-9}$<br><br>144-162 cm: −1.78 [−2.95, −0.61], 0.015<br><br>162-180 cm: −1.46 [−2.63, −0.30], 0.048<br><br>All other bins: p ≥ 0.12 |
| **3I** | Place cell ratio, reward zone vs. rest of belt | WT vs. P301L | 10 WT / 8 P301L mice | Lilliefors: WT non-normal (p = 0.031); P301L normal (p ≥ 0.5) | Mann-Whitney U test, two-tailed | U = 48 | 0.51 | −0.25<br><br>rank-biserial r = −0.20 | n/a |

| | | | | | | | | | |
|---|---|---|---|---|---|---|---|---|---|
| **3K** | Within-section PV correlation (obs. − shuffle) | Group × section (5 × 20 laps, linear) | 10 WT / 8 P301L mice | Q-Q plots inspected | LME:<br>PV r ~ group × section + (1 + section\|mouse) | Group: $F(1, 16.03) = 8.61$<br>Section: $F(1, 16.21) = 24.21$<br>Interaction: $F(1, 16.21) = 1.81$ | 0.0097<br><br>$1.5 × 10^{-4}$<br><br>0.20 | n/a | slope per section<br>WT: 0.022 [0.012, 0.031], $2.3 × 10^{-4}$<br>P301L: 0.012 [0.001, 0.023], 0.029 |
| **4C** | Lap of 50% place cell formation | WT vs. P301L | 10 WT / 8 P301L mice | Lilliefors: normal (WT $p = 0.064$; P301L $p ≥ 0.5$) | Welch's t-test, two-tailed | $t(16.00) = 3.01$ | 0.0083 | 18.9 [5.6, 32.1];<br><br>Hedges' $g = 1.32$ | n/a |
| **4D, left** | PF amplitude, all laps ($Δf/f$) | WT vs. P301L | 10 WT / 8 P301L mice | Lilliefors: WT non-normal ($p = 0.019$); P301L normal ($p ≥ 0.5$) | Mann-Whitney U test, two-tailed | $U = 74$ | 0.0014 | −0.082<br><br>rank-biserial $r = −0.85$ | n/a |
| **4D right** | PF amplitude, active laps ($Δf/f$) | WT vs. P301L | 10 WT / 8 P301L mice | Lilliefors: normal (WT $p = 0.32$; P301L $p ≥ 0.5$); | Mann-Whitney U test, two-tailed | $U = 52$ | 0.32 | −0.025<br><br>rank-biserial $r = −0.30$ | n/a |
| **4E** | PF reliability distribution (% laps with significant events) | WT vs. P301L | 10 WT / 8 P301L mice | not assumed | Exact permutation test of mouse labels on per-mouse distributions | TVD = 0.24 | 0.0053 | n/a | n/a |
| **4H** | COM variability (circular MAD, cm) | WT vs. P301L | 10 WT / 8 P301L mice | Lilliefors: normal (WT $p ≥ 0.5$; P301L $p = 0.42$) | Welch's t-test, two-tailed | $t(11.68) = 1.76$ | 0.10 | 3.2 [−0.8, 7.2];<br><br>Hedges' $g = 0.83$ | n/a |
| **4J** | Peak $Δf/f$ around putative BTSP event | Group × lap (laps: −3 to +5) | 10 WT / 8 P301L mice | Q-Q plots inspected | Two-way RM ANOVA, GG-corrected | Group: $F(1, 16) = 3.88$<br>Lap: $F(2.24, 35.84) = 261.33$<br>Interaction: $F(2.24, 35.84) = 0.90$ | 0.067<br><br>$9.4 × 10^{-23}$<br><br>0.42 | −0.21 [−0.45, 0.02] | n/a |
| **4L left** | BTSP event probability, full belt ($×10^{-2}$) | WT vs. P301L | 10 WT / 8 P301L mice | Lilliefors: normal (WT $p = 0.29$; P301L $p = 0.36$) | Welch's t-test, two-tailed | $t(15.79) = −3.19$ | 0.0058 | −3.1 [−5.2, −1.1];<br><br>Hedges' $g = −1.42$ | n/a |
| **4L middle** | BTSP event probability, RZ ($×10^{-2}$) | WT vs. P301L | 10 WT / 8 P301L mice | Lilliefors: normal (WT $p ≥ 0.5$; P301L $p ≥ 0.5$) | Welch's t-test, two-tailed | $t(15.00) = −3.59$ | 0.0027 | −0.88 [−1.40, −0.36];<br><br>Hedges' $g = −1.63$ | n/a |
| **4L right** | BTSP event probability, | WT vs. P301L | 10 WT / 8 | Lilliefors: normal (WT p = | Welch's t-test, two-tailed | $t(15.97) = −2.54$ | 0.022 | −0.50 [−0.91, −0.08]; | n/a |

| | | | | | | | | | |
|---|---|---|---|---|---|---|---|---|---|
| | away zone ($\times 10^{-2}$) | | P301L mice | 0.16; P301L p ≥ 0.5) | | | | Hedges' g = −1.11 | |
| **4M** | BTSP event ratio, RZ vs. rest of belt | WT vs. P301L | 10 WT / 8 P301L mice | Lilliefors: WT normal (p ≥ 0.5); P301L non-normal (p = 0.028) | Mann-Whitney U test, two-tailed | U = 56 | 0.17 | −0.65<br><br>rank-biserial r = −0.40 | n/a |
| **4N** | Distribution of BTSP events / lap / PC (incl. zero bin) | WT vs. P301L | 10 WT / 8 P301L mice | not assumed | Exact permutation test of mouse labels on per-mouse distributions | TVD = 0.50 | 0.0098 | n/a | n/a |
| **4N inset** | PCs without BTSP events (%) | WT vs. P301L | 10 WT / 8 P301L mice | Lilliefors: WT normal (p = 0.22); P301L non-normal (p = 0.043) | Mann-Whitney U test, two-tailed | U = 30 | 0.41 | 0.6;<br><br>rank-biserial r = 0.25 | n/a |
| **4O** | Median putative BTSP events / lap / PC | WT vs. P301L | 10 WT / 8 P301L mice | Lilliefors: normal (WT p = 0.44; P301L p ≥ 0.5) | Welch's t-test, two-tailed | t(15.54) = −3.24 | 0.0053 | −0.027 [−0.044, −0.009];<br><br>Hedges' g = −1.45 | n/a |
| **4P** | BTSP events in PF (%) | WT vs. P301L | 10 WT / 8 P301L mice | Lilliefors: normal (WT p = 0.41; P301L p ≥ 0.5) | Welch's t-test, two-tailed | t(10.53) = 1.72 | 0.11 | 3.2 [−0.9, 7.4];<br><br>Hedges' g = 0.83 | n/a |
| **4Q** | BTSP spatial variability (circular MAD, cm) | WT vs. P301L | 10 WT / 8 P301L mice | Lilliefors: normal (WT p ≥ 0.5; P301L p = 0.20) | Welch's t-test, two-tailed | t(7.59) = 1.17 | 0.28 | 2.2 [−2.2, 6.6];<br><br>Hedges' g = 0.59 | n/a |
| **4R** | Mean BTSP event amplitude ($\Delta$f/f) | WT vs. P301L | 10 WT / 8 P301L mice | Lilliefors: normal (WT p = 0.37; P301L p ≥ 0.5) | Welch's t-test, two-tailed | t(12.73) = 0.18 | 0.86 | 0.05 [−0.57, 0.67];<br><br>Hedges' g = 0.09 | n/a |
| **4S left** | BTSP / candidate events (%) | Group × amplitude (6 bins) | 10 WT / 8 P301L mice | Q-Q plots inspected | LME: % BTSP ~ group × amplitude + (1\|mouse) | Group: F(1, 15.95) = 8.86<br>Amplitude: F(5, 75.99) = 24.19<br>Interaction: F(5, 75.99) = 0.35 | 0.0089<br><br>$1.8 \times 10^{-14}$<br><br>0.88 | n/a | n/a |
| **4S right** | BTSP / candidate events (%) | Group × position (10 bins, 18 cm) | 10 WT / 8 P301L mice | Q-Q plots inspected | LME: % BTSP ~ group × position + (1\|mouse) | Group: F(1, 16) = 11.05<br>Position: F(9, 144) = 8.07<br>Interaction: F(9, 144) = 1.21 | 0.0043<br><br>$1.3 \times 10^{-9}$<br><br>0.30 | n/a | n/a |

| | | | | | | | | | |
|---|---|---|---|---|---|---|---|---|---|
| **S2A** | Reconstructed axon lengths<br><br>Reconstructed axon diameters | WT vs. P301L | 4 WT/5 P301L mice | not assumed | Mann-Whitney U-test<br><br>Mann-Whitney U-test | U=0<br><br>U=8 | 0.016<br><br>0.73 | | n/a |
| **S2B** | Reconstructed branch lengths<br><br>Dendritic spine neck lengths | WT vs. P301L | 5 WT/6 P301L mice | not assumed | Mann-Whitney U-test<br><br>Two-tailed Kolmogorov-Smirnov test | U=12<br><br>D=0.079 | 0.662<br><br>0.0003 | | n/a |
| **S2C** | Apical oblique spine density<br><br>Basal spine density | WT vs. P301L | 5 WT/6 P301L mice | not assumed | Mann-Whitney U-test<br><br>Mann-Whitney U-test | U=11<br><br>U=14 | 0.537<br><br>0.931 | | n/a<br><br>n/a |
| **S2D** | Density of CLEC7A microglia | WT vs. P301L | 3 WT/4 P301L mice | | Two-way ANOVA | Main effect of region: F(2,15)=192.2; Main effect of virus F(1,15)=8.473; Interaction F(2,15)=10.94 | Region: P<0.0001<br>Virus: P=0.018<br>Interaction: P=0.0012 | | Holm-Sidak’s multiple comparison test: SLM, P=0.0002 |
| **S3A** | PF amplitude, all laps (log Δf/f) | Group × position (5 bins, 36 cm) | 10 WT / 8 P301L mice; 1,880 PFs | Residuals (log scale): approx. normal | LME: log amplitude ~ group × position + (1\|mouse) + (1\|mouse:position) | Group: F(1, 16.89) = 7.28<br>Position: F(4, 86.06) = 6.22<br>Interaction: F(4, 86.06) = 0.49 | 0.015<br><br>$1.9 \times 10^{-4}$<br><br>0.74 | n/a | n/a |
| **S3B** | PF amplitude, all active laps (log Δf/f) | Group × position (5 bins, 36 cm) | 10 WT / 8 P301L mice; 1,880 PFs | Residuals (log scale): approx. normal | LME: log amplitude ~ group × position + (1\|mouse) + (1\|mouse:position) | Group: F(1, 16.38) = 0.44<br>Position: F(4, 72.77) = 2.92<br>Interaction: F(4, 72.77) = 1.36 | 0.52<br><br>0.027<br><br>0.26 | n/a | n/a |
| **S4A** | Mean event amplitude, place cells (Δf/f) | WT vs. P301L | 10 WT / 8 P301L mice | Lilliefors: normal (WT p ≥ 0.5; P301L p = 0.44) | Welch's t-test, two-tailed | t(9.62) = 0.42 | 0.69 | 0.030 [−0.130, 0.189];<br><br>Hedges' g = 0.20 | n/a |
| **S4B** | Mean event amplitude, active cells (Δf/f) | WT vs. P301L | 10 WT / 8 P301L mice | Lilliefors: normal (WT p ≥ 0.5; P301L p ≥ 0.5) | Welch's t-test, two-tailed | t(10.22) = 0.38 | 0.71 | 0.024 [−0.118, 0.166];<br><br>Hedges' g = 0.18 | n/a |
| **S4C** | Mean event amplitude, place cells (Δf/f) | WT vs. P301L | 9 WT / 8 P301L mice | Lilliefors: normal (WT p ≥ 0.5; P301L p ≥ 0.5) | Welch's t-test, two-tailed | t(13.73) = 0.50 | 0.62 | 0.025 [−0.082, 0.132];<br><br>Hedges' g = 0.23 | n/a |
| **S4D** | Mean event amplitude, | WT vs. P301L | 9 WT / 8 | Lilliefors: normal (WT p ≥ | Welch's t-test, two-tailed | t(14.99) = 0.65 | 0.53 | 0.027 [−0.060, 0.112]; | n/a |

| | | | | | | | | | |
|---|---|---|---|---|---|---|---|---|---|
| | active cells ($\Delta f/f$) | | P301L mice | 0.5; P301L p = 0.38) | | | | Hedges' g = 0.30 | |
| **S5A** | BTSP event probability, full belt ($\times 10^{-2}$) | Group × section (10 × 10 laps) | 10 WT / 8 P301L mice | Q-Q plots inspected | LME: probability ~ group × section + (1\|mouse) | Group: F(1, 16.00) = 9.73<br>Section: F(9, 141.02) = 2.58<br>Interaction: F(9, 141.02) = 2.46 | 0.0066<br>0.0088<br>0.013 | n/a | early vs late:<br>WT: −3.0 [−4.1, −2.0], 1.7 × 10-7<br>P301L: −0.4 [−1.6, 0.8], 0.51 |
| **S5B** | BTSP event probability, reward zone ($\times 10^{-2}$) | Group × section (10 × 10 laps) | 10 WT / 8 P301L mice | Q-Q plots inspected | LME: probability ~ group × section + (1\|mouse) | Group: F(1, 15.97) = 12.60<br>Section: F(9, 141.00) = 2.10<br>Interaction: F(9, 141.00) = 1.50 | 0.0027<br>0.033<br>0.15 | n/a | early vs late:<br>WT: −0.54 [−0.86, −0.21], 0.0030<br>P301L: −0.17 [−0.54, 0.20], 0.36 |
| **S5C** | BTSP event probability, away zone ($\times 10^{-2}$) | Group × section (10 × 10 laps) | 10 WT / 8 P301L mice | Q-Q plots inspected | LME: probability ~ group × section + (1\|mouse) | Group: F(1, 15.98) = 5.88<br>Section: F(9, 141.02) = 2.34<br>Interaction: F(9, 141.02) = 1.76 | 0.028<br>0.017<br>0.081 | n/a | early vs late:<br>WT: −0.58 [−0.88, −0.29], 2.7 × 10-4<br>P301L: −0.21 [−0.55, 0.12], 0.20 |
| **S6B left** | BTSP event probability, place cells, full belt ($\times 10^{-2}$) | WT vs. P301L | 10 WT / 8 P301L mice | Lilliefors: normal (WT p = 0.11; P301L p = 0.29) | Welch's t-test, two-tailed | t(14.54) = −3.16 | 0.0066 | −3.4 [−5.8, −1.1];<br>Hedges' g = −1.44 | n/a |
| **S6B middle** | BTSP event probability, place cells, reward zone ($\times 10^{-2}$) | WT vs. P301L | 10 WT / 8 P301L mice | Lilliefors: normal (WT p ≥ 0.5; P301L p ≥ 0.5) | Welch's t-test, two-tailed | t(13.02) = −3.41 | 0.0047 | −1.0 [−1.7, −0.4];<br>Hedges' g = −1.58 | n/a |
| **S6B right** | BTSP event probability, place cells, away zone ($\times 10^{-2}$) | WT vs. P301L | 10 WT / 8 P301L mice | Lilliefors: normal (WT p = 0.26; P301L p ≥ 0.5) | Welch's t-test, two-tailed | t(15.98) = −2.23 | 0.041 | −0.5 [−0.9, −0.02];<br>Hedges' g = −0.98 | n/a |
| **S7A** | Peak $\Delta f/f$ around putative BTSP event (top-5% threshold) | Group × lap (laps −3 to +5) | 10 WT / 8 P301L mice | Q-Q plots inspected | Two-way RM ANOVA, GG-corrected | Group: F(1, 16) = 3.08<br>Lap: F(1.72, 27.46) = 242.82<br>Interaction: F(1.72, 27.46) = 0.78 | 0.098<br>$1.6 \times 10^{-17}$<br>0.45 | −0.21 [−0.46, 0.05] | n/a |
| **S7C left** | BTSP event probability, full belt, top 5% threshold ($\times 10^{-2}$) | WT vs. P301L | 10 WT / 8 P301L mice | Lilliefors: normal (WT p = 0.068; P301L p = 0.46) | Welch's t-test, two-tailed | t(15.94) = −3.31 | 0.0044 | −1.6 [−2.6, −0.6];<br>Hedges' g = −1.47 | n/a |
| **S7C middle** | BTSP event probability, reward zone, top 5% threshold ($\times 10^{-2}$) | WT vs. P301L | 10 WT / 8 P301L mice | Lilliefors: normal (WT p = 0.27; P301L p = 0.25) | Welch's t-test, two-tailed | t(15.52) = −3.32 | 0.0045 | −0.41 [−0.66, −0.15];<br>Hedges' g = −1.49 | n/a |

| | | | | | | | | | |
|---|---|---|---|---|---|---|---|---|---|
| **S7C right** | BTSP event probability, away zone, top 5% threshold ($\times 10^{-2}$) | WT vs. P301L | 10 WT / 8 P301L mice | Lilliefors: normal (WT $p \geq 0.5$; P301L $p \geq 0.5$) | Welch's t-test, two-tailed | $t(15.92) = -2.70$ | 0.016 | −0.27 [−0.48, −0.06];<br><br>Hedges' $g = -1.18$ | n/a |
| **S7D** | Peak $\Delta f/f$ around putative BTSP event (top 15% threshold) | Group × lap (laps −3 to +5) | 10 WT / 8 P301L mice | Q-Q plots inspected | Two-way RM ANOVA, GG-corrected | Group: $F(1, 16) = 6.98$<br>Lap: $F(2.77, 44.30) = 295.86$<br>Interaction: $F(2.77, 44.30) = 2.44$ | 0.018<br><br>$9.8 \times 10^{-29}$<br><br>0.082 | −0.27 [−0.48, −0.05] | n/a |
| **S7F left** | BTSP event probability, full belt, top 15% threshold ($\times 10^{-2}$) | WT vs. P301L | 10 WT / 8 P301L mice | Lilliefors: normal (WT $p = 0.40$; P301L $p = 0.35$) | Welch's t-test, two-tailed | $t(15.81) = -3.19$ | 0.0058 | −5.0 [−8.3, −1.7];<br><br>Hedges' $g = -1.42$ | n/a |
| **S7F middle** | BTSP event probability, reward zone, top 15% threshold ($\times 10^{-2}$) | WT vs. P301L | 10 WT / 8 P301L mice | Lilliefors: normal (WT $p = 0.21$; P301L $p \geq 0.5$) | Welch's t-test, two-tailed | $t(15.36) = -3.83$ | 0.0016 | −1.5 [−2.3, −0.7];<br><br>Hedges' $g = -1.73$ | n/a |
| **S7F right** | BTSP event probability, away zone, top 15% threshold ($\times 10^{-2}$) | WT vs. P301L | 10 WT / 8 P301L mice | Lilliefors: normal (WT $p = 0.064$; P301L $p \geq 0.5$) | Welch's t-test, two-tailed | $t(15.86) = -2.45$ | 0.026 | −0.81 [−1.51, −0.11];<br><br>Hedges' $g = -1.07$ | n/a |
